# Reduced transposable element defense in the male germline across the *Drosophila nasuta* group

**DOI:** 10.64898/2026.12.17.774870

**Authors:** Carolus Chan, Doris Bachtrog

## Abstract

Transposable elements (TEs) pose a persistent threat to germline genome integrity, yet most of our understanding of TE suppression in *Drosophila* comes from the female germline. Here, we compare transcriptional, small-RNA, and chromatin-based TE regulation between testes and ovaries across five species of the *Drosophila nasuta* group. In every species, dozens of TE families are significantly more highly expressed in testes than in ovaries, and this bias persists among TE families that are not enriched on the Y chromosome. Testes show reduced H3K9me3 enrichment at repetitive regions, fewer TE-derived piRNAs, and fewer TE families show a ping-pong signature. Despite these quantitative differences, piRNA abundance and H3K9me3 enrichment remain strongly coupled in both sexes, and H3K9me3 is associated with reduced TE expression to a similar extent in testes and ovaries. Sense piRNA abundance is positively correlated with steady-state TE expression, consistent with more active TE families supplying more transcripts for secondary piRNA production. Together, our results reveal a conserved sex-specific asymmetry in genome defense against TEs, whereby the male gonad deploys heterochromatic and piRNA-mediated TE defenses less extensively. We suggest that sex-specific constraints on germline regulation may shape the evolutionary conflict between hosts and transposable elements.

## Introduction

Transposable elements (TEs) are mobile genetic sequences that can move within genomes and thereby pose a major threat to genome stability. Their mobilization can disrupt coding or regulatory regions and cause mutations that may be transmitted to future generations when transposition occurs in the germline (Kazazian 2004; Goodier and Kazazian 2008). To mitigate these deleterious effects, eukaryotes have evolved complex defense systems to silence TE activity at both transcriptional and post-transcriptional levels (Slotkin and Martienssen 2007; Bourque et al. 2018). These silencing mechanisms are particularly important in the germline, where maintaining genomic integrity is essential for fertility and offspring fitness.

In animals, the PIWI-interacting RNA (piRNA) pathway constitutes the primary defense system against TEs. piRNAs are small RNAs (23-30 nt) that associate with PIWI-family Argonaute proteins to recognize and silence TE transcripts (Siomi et al. 2011; Ozata et al. 2019). They are produced from piRNA clusters, specialized genomic regions consisting of fragmented TE insertions that act as a molecular “memory” of past TE invasions (Brennecke et al. 2007).

In the nucleus, piRNA-guided Piwi promotes heterochromatin formation at TE loci and represses their transcription (Sienski et al. 2012; Le Thomas et al. 2013). In the cytoplasm, Aubergine-bound antisense piRNAs guide cleavage of complementary TE transcripts. This cleavage can initiate ping-pong amplification, which replenishes and expands the pool of antisense piRNAs available to target additional transcripts from the same TE family, thereby reinforcing post-transcriptional silencing (Gunawardane et al. 2007; Li et al. 2009; Czech and Hannon 2016). Together, these processes form a multilayered defense that protects the germline genome from transposon activation.

Despite the importance of these pathways in both sexes, most of our understanding of TE suppression and piRNA biology is derived from studies of the *Drosophila* ovary. However, emerging evidence suggests that TE activity and the mechanisms used to silence them are not uniform across the sexes. For instance, testes produce large quantities of piRNAs but often from different genomic clusters and with distinct ping-pong partners, reflecting divergent regulatory architectures between male and female germlines (Quénerch’du et al. 2016; Chen, Luo, et al. 2021; Chen, Kotov, et al. 2021). Furthermore, many TE families in *Drosophila* are more highly expressed in testes than in ovaries (Saint-Leandre et al. 2020; Lawlor et al. 2021), suggesting that TE silencing in the male germline may be less efficient or fundamentally different. These sex-specific differences may stem from unique chromatin environments—such as the highly permissive transcriptional state of spermatocytes (Lawlor et al. 2021)—or the absence of certain silencing layers, like the somatic follicle-cell piRNA pathway, which is exclusive to females (Malone et al. 2009).

To investigate the evolution of these sex-specific TE control mechanisms, we performed a comparative analysis of the transcriptional and post-transcriptional silencing pathways across five species in the *Drosophila nasuta* species group. By integrating transcriptional, small RNA, and epigenetic profiles from both testes and ovaries, and using chromosome-level genome assemblies and species-specific repeat libraries (Wei et al. 2022), we establish a comparative framework for understanding how TE expression and piRNA-mediated silencing diverge between males and females, and how these dynamics evolve across closely related species.

## Results

### Transposable elements are expressed at higher levels in testes than in ovaries

To explore whether TEs are differentially regulated in male and female gonads, we analyzed (replicate) polyA-selected RNA-seq data from testes and ovaries from five species in the *D. nasuta* species group (Wei et al. 2022). Expression data from each species were mapped to the focal genomes (generated from females and thus lacking a Y chromosome assembly) to quantify TE expression in ovaries and testes (see Methods for details, **Figure S1**).

For each species, we find TEs to be more highly expressed in testes than in ovaries (**Figure 1A, Figure S2**). In particular, we find 92 vs. 3 testis-biased vs. ovary-biased TEs in *D. albomicans*, 90 vs. 4 in *D. nasuta*, 110 vs. 6 in *D. kepulauana*, 71 vs. 7 in *D. s. sulfurigaster* and 117 vs. 12 in *D. pallidifrons* (**Table 1, Figure 1C**). Thus, we find that dozens of TEs are expressed significantly more in the testes than in the ovaries for each species investigated.

**Table 1.** Y-enriched and sex-biased TE families in each species (of 318 TE families). Testis- and ovary-biased: DESeq2 adjusted *P* < 0.05 and |log2 fold change| > 1. Y-enriched: log2 male:female genomic coverage > 1.

| **Species** | **# Y-enriched TEs** | **# TEs testis-biased** | **# of TEs ovary-biased** | **# Y-enriched TEs testis-biased** |
|---|---|---|---|---|
| *D. albomicans* | 55 | 92 | 3 | 20 |
| *D. nasuta* | 4 | 90 | 4 | 2 |
| *D. kepulauana* | 78 | 110 | 6 | 43 |
| *D. s. sulfurigaster* | 55 | 71 | 7 | 20 |
| *D. pallidifrons* | 44 | 117 | 12 | 25 |

**Figure 1.**
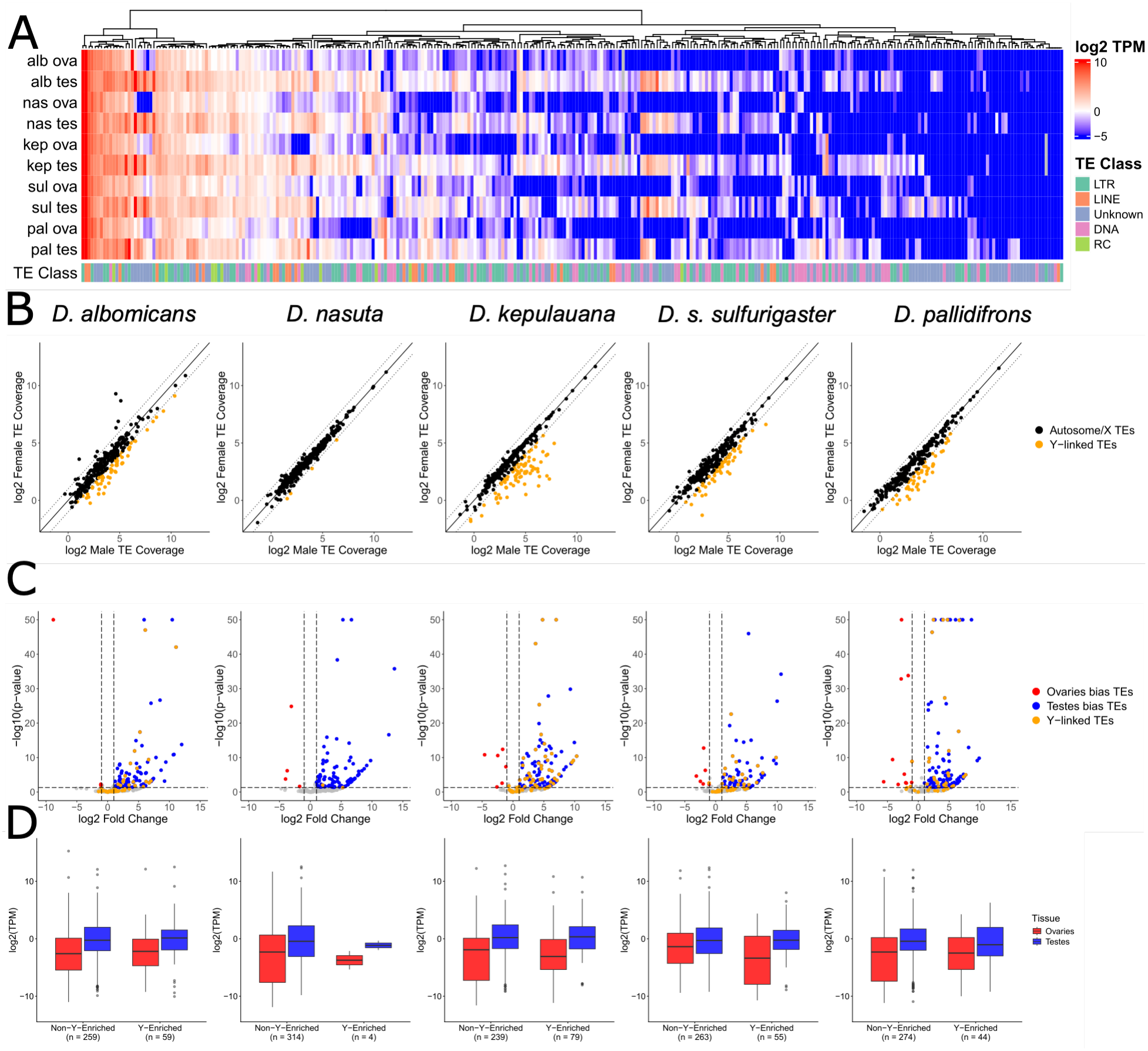
Elevated TE expression in testes is not fully explained by Y enrichment. (A) Heatmap showing TE expression in testes and ovaries across the five species. TE families are clustered by expression pattern, and TE class is indicated below the heatmap. (B) Male versus female genomic coverage for each TE family, normalized by median autosomal coverage. Orange points indicate Y-enriched TEs, defined as having a log2 male-to-female coverage ratio > 1. (C) Volcano plots showing differential expression of 318 TE families between testes and ovaries. Y-enriched TEs are highlighted in orange. Non-Y-enriched TEs with an adjusted *p*-value < 0.05 and log2 fold change > 1 were classified as testis-biased (blue), whereas those with an adjusted *p*-value < 0.05 and log2 fold change < −1 were classified as ovary-biased (red). (D) TE expression in ovaries and testes, separated into non-Y-enriched and Y-enriched TE families.

In many Drosophila species, males carry a large, repeat-rich Y chromosome, and it is possible that increased repeat expression in testes is due to expression of Y-linked TEs (Brown et al. 2020a; Brown et al. 2020b; Wei et al. 2020; Chang et al. 2022) (Lawlor et al. 2021). Our species lack a Y chromosome assembly, and we thus cannot directly infer Y linkage of TEs. We therefore used read coverage from male and female genomic libraries of each species, to identify TEs that are enriched in male genomic reads and thus presumably located on the Y (see Methods). The number of Y-enriched TEs inferred between species varies considerably, with only 4 Y-enriched TEs in *D. nasuta* and 79 in *D. kepulauana* (**Table 1, Figure 1B**). Y-enriched TEs are more often testis-biased than other TEs in three of the five species (*D. kepulauana*: 55% vs. 28%; *D. s. sulfurigaster*: 36% vs. 19%; *D. pallidifrons*: 57% vs. 34%; Fisher’s exact test, *P* < 0.01 in each; Table 1), suggesting that Y-linked copies contribute to the testis expression of some TE families. However, in every species most testis-biased TEs are not Y-enriched, and TEs with similar genomic abundance in males and females show a pronounced excess of testis-biased over ovary-biased expression (**Figure 1C, 1D**).

Thus, although Y-linked copies may contribute to the expression of some TE families, Y linkage cannot account for the overall excess of TE expression in testes, which instead suggests that TE suppression is less effective in testes than in ovaries. TEs are silenced by two main mechanisms: Transcriptional silencing through heterochromatin formation and post-transcriptional silencing through RNAi (Yang and Xi 2017). Below, we investigate if either or both mechanisms are compromised in testes compared to ovaries.

### Testes show less heterochromatin enrichment than ovaries

Active TEs are typically silenced by repressive heterochromatin, marked by tri-methylation of histone H3 at lysine 9 (H3K9me3). We used Chromatin immunoprecipitation (ChIP) to profile H3K9me3 enrichment in both testes and ovaries (**Figure S3**). To normalize H3K9me3 ChIP data, we used both Input sequencing (**Figure 2**) and H3 profiles (**Figure S4, S5**, see Methods). **Figure 2A** shows genome-wide enrichment of heterochromatin in testes and ovaries in the five species investigated. We find that H3K9me3 is generally enriched in repeat-rich regions across all species, including the pericentromere and the heterochromatic 4^th^ chromosome, as well as highly repetitive, unplaced scaffolds (presumably pericentric scaffolds), both in ovaries and in testes. Background H3K9me3 enrichment is similar in low repeat regions for both testes and ovaries (**Figure 2B**). However, H3K9me3 enrichment is substantially lower at repeat-rich regions in testes compared to ovaries (Figure 2B), for each species investigated. Note that a similar pattern is seen when normalizing with H3 ChIP reads instead of Input sequencing, indicating that this difference is not explained by differences in overall histone abundance between testes and ovaries (**Figure S4, S5**). When quantifying H3K9me3 enrichment specifically at annotated TE families, we typically see less heterochromatin across most TE families in testes compared to ovaries, across all species (**Figure 2C**).

**Figure 2.**
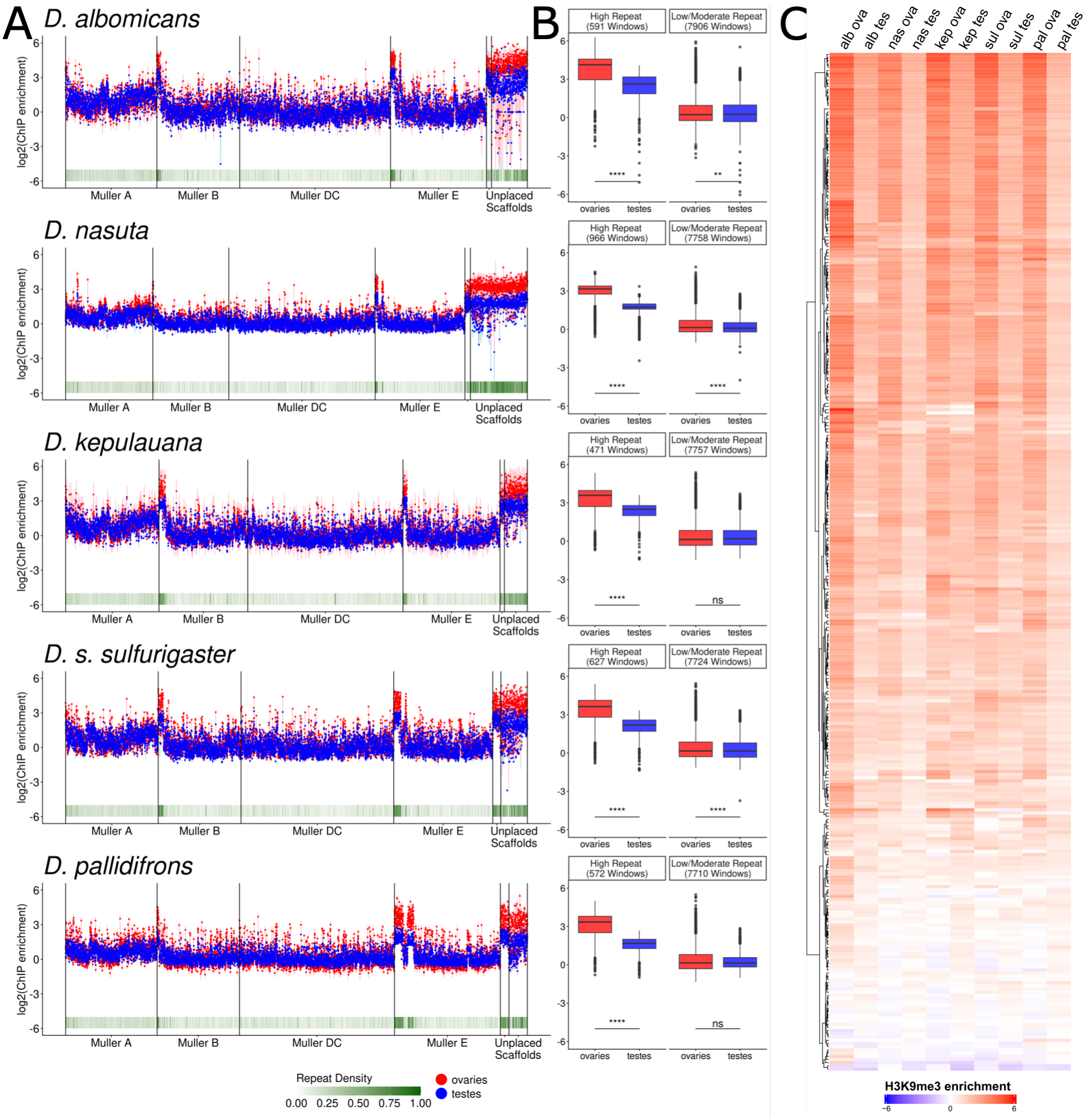
H3K9me3 enrichment at repetitive regions is substantially reduced in testes. (A) Genome-wide H3K9me3 enrichment calculated in 20-kb windows for ovaries (red) and testes (blue) across the five species. Repeat density is shown below each plot in green. Muller F, which is unlabeled, is located immediately to the left of the unplaced scaffolds. (B) Boxplots comparing H3K9me3 enrichment between high-repeat windows (repeat density > 0.5) and low/moderate-repeat windows (repeat density < 0.5) in ovaries and testes across species. (C) Heatmap of H3K9me3 enrichment across annotated TE families in ovaries and testes. TE families are hierarchically clustered by H3K9me3 enrichment pattern.

Thus, while repetitive regions are targeted by heterochromatin in both testes and ovaries, total heterochromatin enrichment is substantially less in testes compared to ovaries, in all five species examined. In contrast, H3K9me3 enrichment is similar for male and female carcass (whole flies with testis or ovaries removed) across the genome, indicating that reduced heterochromatin is specific to the testis and not a general feature of males (**Figure S6**). Less H3K9me3 enrichment at repetitive regions in testes suggests that transcriptional suppression of TEs through heterochromatin formation is generally weakened in testes relative to ovaries.

### Testes produce fewer piRNAs than ovaries

In addition to transcriptional silencing through heterochromatin formation, TEs are also silenced post-transcriptionally via RNAi (Brennecke et al. 2007). In gonads, short piRNAs are being used to target mRNAs produced from TEs leading to their degradation. To characterize the piRNA profile in male and female gonads, we sequenced replicate small RNAs from testes and ovaries of each species (**Figure S7, S8**). Mapping and annotation of small RNA reads was done using a pipeline following (Chen, Kotov, et al. 2021). The 23-30 nt reads show the expected 1U bias characteristic of piRNAs in both testes and ovaries (**Figure S9**).

In agreement with previous findings from the model *D. melanogaster* (Chen, Kotov, et al. 2021), we find large differences in the expression of major classes of small RNAs between ovaries and testes, in all five species examined (**Figure 3A**). Ovaries show a clear bimodal distribution of small RNAs, with comparable abundances of piRNAs (23-30-nt) and miRNAs (21-22-nt). piRNAs are generally the most abundant short RNAs in ovaries across species (46-77%; **Table 2**), followed by miRNAs (14-43%; Table 2). Note that piRNAs and miRNAs show similar abundance in *D. pallidifrons* ovaries, but show a >5-fold difference in *D. albomicans* (Table 2), indicating that the exact composition of short RNAs can change rapidly across closely related species. 21-22-nt endo-siRNA (mapping to protein-coding genes or intergenic regions) are generally of low abundance in ovaries (2-3%).

**Table 2.** Composition of small RNA reads in ovaries and testes. piRNAs: 23-30 nt; miRNAs and endo-siRNAs: 21-22 nt (see Methods).

|  | Ovary |  |  | Testis |  |  |
| **Species** | **%piRNA** | **%endo siRNA** | **%miRNA** | **%piRNA** | **%endo siRNA** | **%miRNA** |
|---|---|---|---|---|---|---|
| *D. albomicans* | 77.2% | 2.3% | 14.3% | 21.8% | 5.7% | 66.6% |
| *D. nasuta* | 62.8% | 3.3% | 25.4% | 20.0% | 7.8% | 62.4% |
| *D. kepulauana* | 62.1% | 2.1% | 27.2% | 19.3% | 9.8% | 59.6% |
| *D. s. sulfurigaster* | 53.7% | 1.7% | 37.0% | 18.7% | 14.2% | 61.0% |
| *D. pallidifrons* | 46.2% | 2.6% | 42.5% | 14.9% | 10.0% | 68.1% |

**Figure 3.**
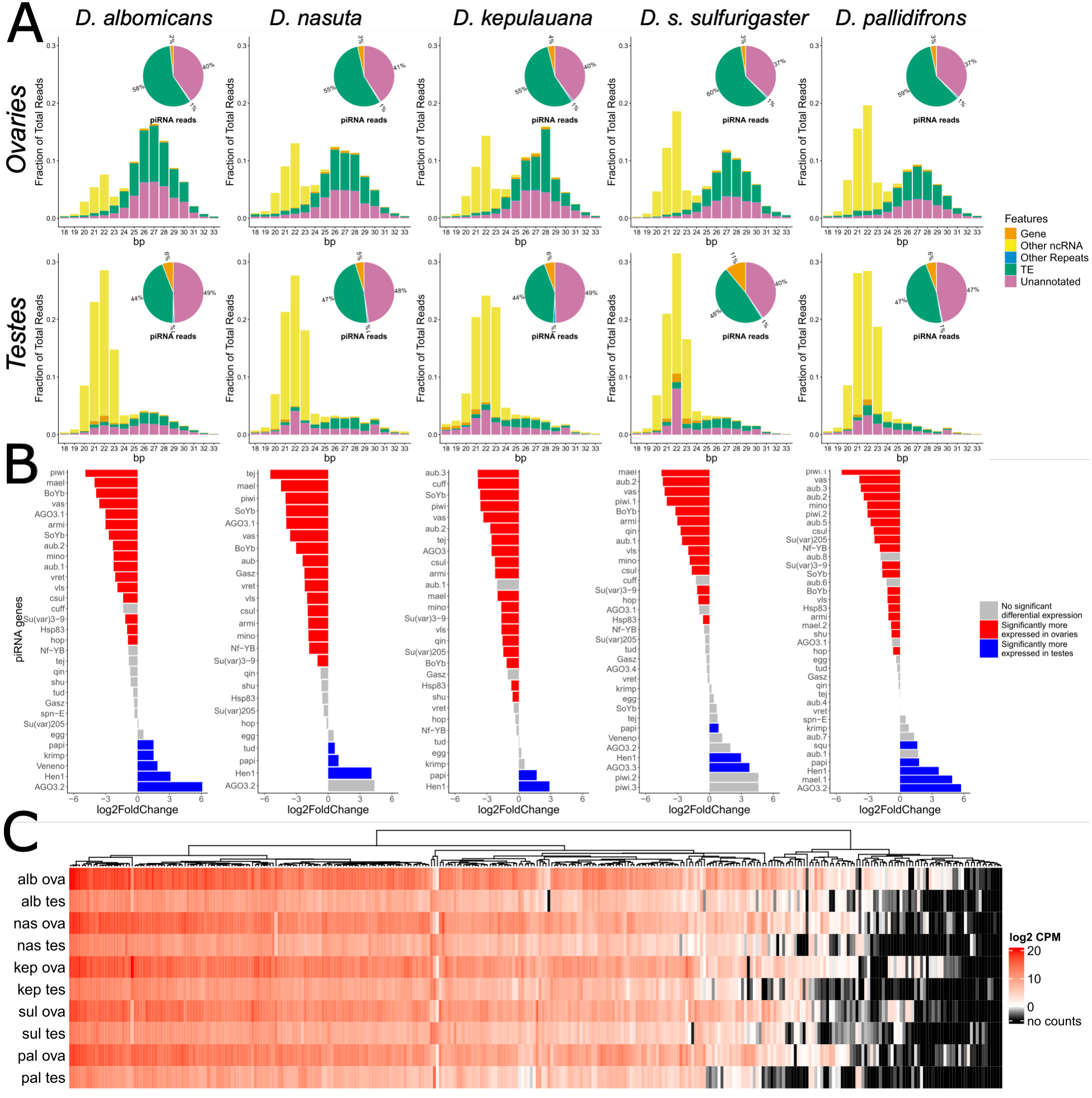
piRNAs and piRNA-pathway genes show reduced expression in testes relative to ovaries. (A) Histograms showing the size distribution of small RNA reads, color-coded by the genomic feature to which they map. Pie charts show the genomic annotation of piRNA-sized reads (23-30 nt). (B) Differential expression of piRNA-pathway genes between testes and ovaries across the five species. Gene names ending in “.X” denote duplicated copies. (C) Heatmap showing piRNA abundance mapped to annotated TE families, expressed as counts per million (CPM) normalized to a set of stable miRNAs (see Methods). Black indicates no piRNA reads mapped to that TE family.

In testes of each species, a much larger fraction of short RNAs is comprised of miRNAs (60-68%), and only 15-22% of short RNAs are piRNAs. The fraction of endo-siRNAs is also higher in testes compared to ovaries, and varies by roughly 2-fold between species (between 6-14% of short RNAs map to endo-siRNAs).

Thus, the overall distribution of short RNA profiles differs dramatically among testes and ovaries, across all species. Testes always produce a much smaller fraction of piRNAs relative to ovaries, which may suggest a weaker piRNA response in the testes relative to ovaries. Indeed, we find genes involved in piRNA production (“piRNA-genes”) to be typically expressed at lower levels in testes relative to ovaries (**Figure 3B**). Intriguingly, several piRNA genes are duplicated in the different species in the *nasuta* group (**Table 3**). All species (apart from *D. kepulauana*) have a duplicated copy of *AGO3* with testis-biased expression, *aubergine* is duplicated in most species (not *D. nasuta*), and has up to 8 copies (in *D. pallidifrons*), most of which are ovary-biased. *Piwi* is also duplicated in two species (*D. pallidifrons and D. s. sulfurigaster*), with the additional copies showing both ovary- and testis-biased transcription. In *D. pallidifrons, maelstrom* is also duplicated (**Table 3**). Thus, despite considerable copy-number evolution of piRNA pathway genes in the *nasuta* group, piRNA genes are generally expressed at a lower level in testes, which may contribute to less piRNA production in the testes.

**Table 3.** Copy number of piRNA pathway genes in each species.

| Species | AGO3 | aub | piwi | mael |
|---|---|---|---|---|
| *D. albomicans* | 2 | 2 | 1 | 1 |
| *D. nasuta* | 2 | 1 | 1 | 1 |
| *D. kepulauana* | 1 | 3 | 1 | 1 |
| *D. s. sulfurigaster* | 4 | 2 | 3 | 1 |
| *D. pallidifrons* | 2 | 8 | 2 | 2 |

In addition to being less abundant in the testes, a smaller fraction of piRNAs are targeting TEs in testes compared to ovaries (**Figure 3A**). Across species, between 55-60% of piRNA reads in ovaries map to annotated TEs, but only 44-48% in testes. Conversely, a larger fraction of piRNA reads map to genes in testes (5-11%) than in ovaries (2-4%), a pattern consistent with the proposed involvement of small RNA pathways in sex chromosome conflict during spermatogenesis (Bachtrog et al. 2019; Vedanayagam et al. 2023; Chen et al. 2025). Almost all TE families have fewer piRNAs mapping to them in testes than in ovaries, in all five species (**Figure 3C**).

To conclude, piRNAs appear both less abundant in testes relative to ovaries, and a smaller fraction of piRNAs produced are derived from TEs.

### Less comprehensive ping-pong response against TEs in the male gonads

In addition to generation of piRNAs from designated piRNA clusters, piRNAs are also generated secondarily via the “ping-pong” amplification cycle. There, Aubergine (Aub)-bound antisense piRNAs cleave sense transposon transcripts to generate Ago3-loaded sense piRNAs, which in turn cleave antisense transcripts to regenerate Aub-bound antisense piRNAs (Gunawardane et al. 2007; Li et al. 2009; Czech and Hannon 2016). This reciprocal cleavage produces piRNA pairs with a characteristic 10-nucleotide 5′ overlap, known as the ping-pong signature.

To test for secondary piRNA amplification of TEs in ovaries and testes, we calculated a ping-pong z-score for each TE family — an enrichment score for the 10-nucleotide 5′ overlap between complementary piRNA pairs. Across all five species, testes show a markedly weaker ping-pong signature than ovaries (**Figure 4**): many fewer TE families show any detectable ping-pong signal in testes (**Figure 4A, B**), and the number of TEs with a clear ping-pong signature (z > 3) is consistently lower in testes (48-147 TEs) than in ovaries (154-227 TEs; **Figure 4C**). Weighted z-scores, which incorporate piRNA abundance and therefore also reflect the lower piRNA levels in testes, show the same pattern: most TE families show stronger ping-pong amplification in ovaries (**Figure 4B**).

**Figure 4.**
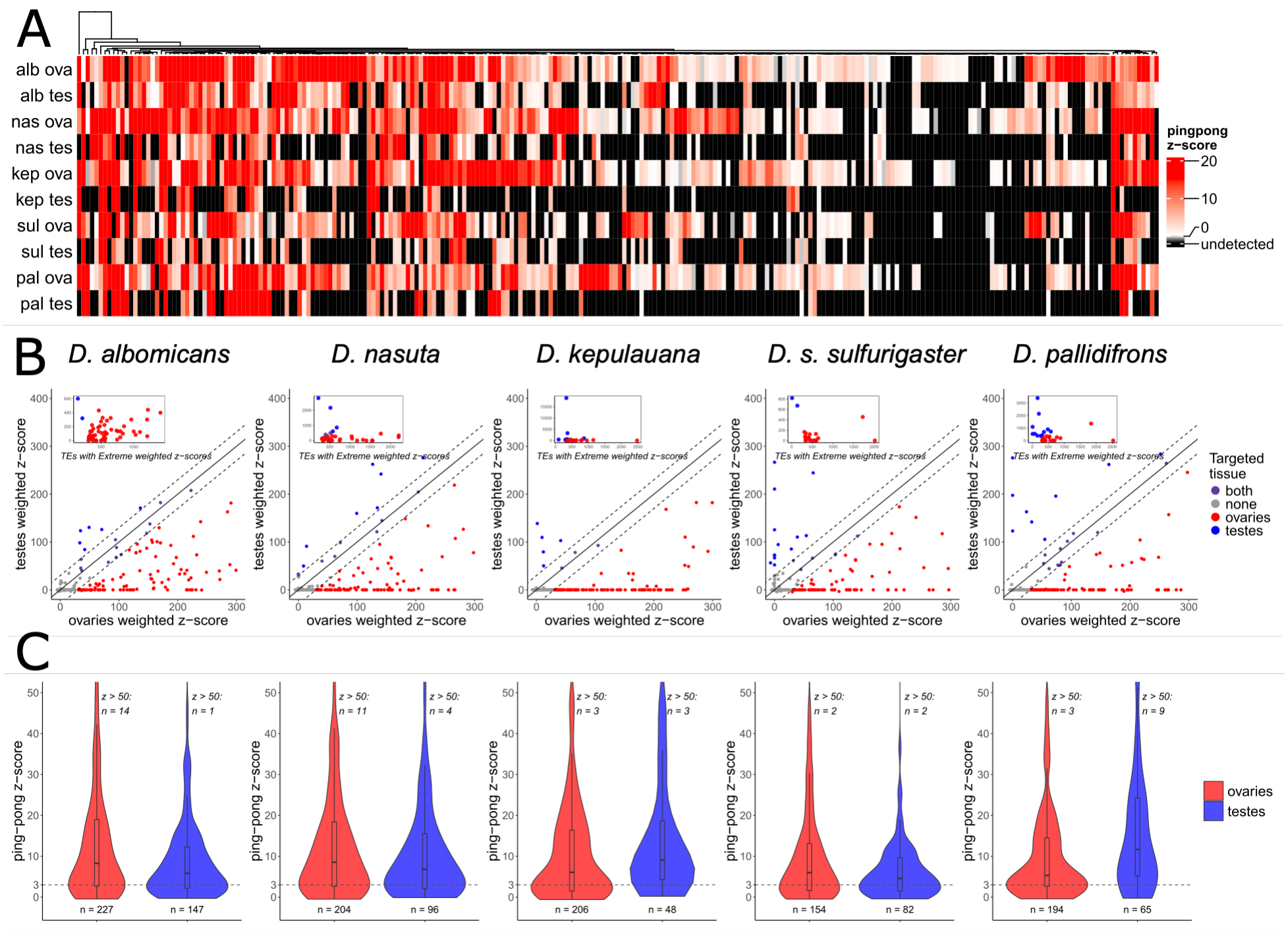
Ping-pong signatures are detected in both gonads but are generally stronger in ovaries. (A) Heatmap of ping-pong z-scores in testes and ovaries across the five species. TE families for which no z-score could be calculated in any species or tissue are excluded. Black indicates TE families with no mapped piRNAs, an incalculable z-score, or substantial disagreement between replicates. (B) Comparison of piRNA-abundance-weighted ping-pong z-scores between ovaries and testes. Red points indicate ovary-biased ping-pong activity (>4-fold difference), blue points indicate testis-biased activity (>4-fold difference), and purple points indicate TE families with z-scores > 3 in both tissues that fall within fourfold of the diagonal. Gray points indicate TE families with z-scores < 3. Insets show TE families with exceptionally high weighted z-scores. (C) Violin plots showing the distribution of ping-pong z-scores in ovaries and testes. TE families with z-scores > 50 are excluded from the plotted distributions.

Weaker ping-pong amplification in testes is not absolute. A subset of TE families shows substantially higher, sometimes extreme, ping-pong z-scores in testes than in ovaries (see insets in **Figure 4B**), and which TEs fall into this category differs across species. This is also apparent among TEs with z > 50: ovaries still contain far more of these strongly ping-pong-active TEs than testes in *D. albomicans* (14 vs. 1) and *D. nasuta* (11 vs. 4), but the counts are essentially tied in *D. kepulauana* (3 vs. 3) and *D. s. sulfurigaster* (2 vs. 2), and in *D. pallidifrons* testes actually contain three times as many strongly ping-pong-active TEs as ovaries (9 vs. 3). Together, these patterns suggest that the reduced ping-pong amplification typical of testes reflects TE- and species-specific differences in silencing, rather than a uniform, indiscriminate weakening of the pathway in the testes.

### Heterochromatin, post-transcriptional silencing & TE activities

What drives differences in TE expression and heterochromatin formation between sexes? To understand how differences in pre- and post-transcriptional silencing contribute to differences in TE expression between sexes, we examined bivariate correlations among heterochromatin enrichment, piRNA abundance, and TE expression. Because both TE expression and piRNA abundance covary with TE copy number (**Figures S10, S11**), we normalized both measures by genomic copy number. We restricted the primary analysis to TE families with detectable expression; the corresponding analysis including all 318 TE families is shown in **Figure S12**.

In each species, we find that heterochromatin enrichment is strongly positively correlated with piRNA production across TE families, in both testes and ovaries (**Figure 5A**). Correlation coefficients (ρ) between H3K9me3 enrichment over TEs and piRNA mapping in ovaries range from 0.67-0.78, and are slightly lower in testes (ρ between 0.63-0.72). This correlation is expected if heterochromatin formation is initiated by piRNA targeting, where repeats that produce more piRNAs accumulate higher levels of heterochromatin.

**Figure 5.**
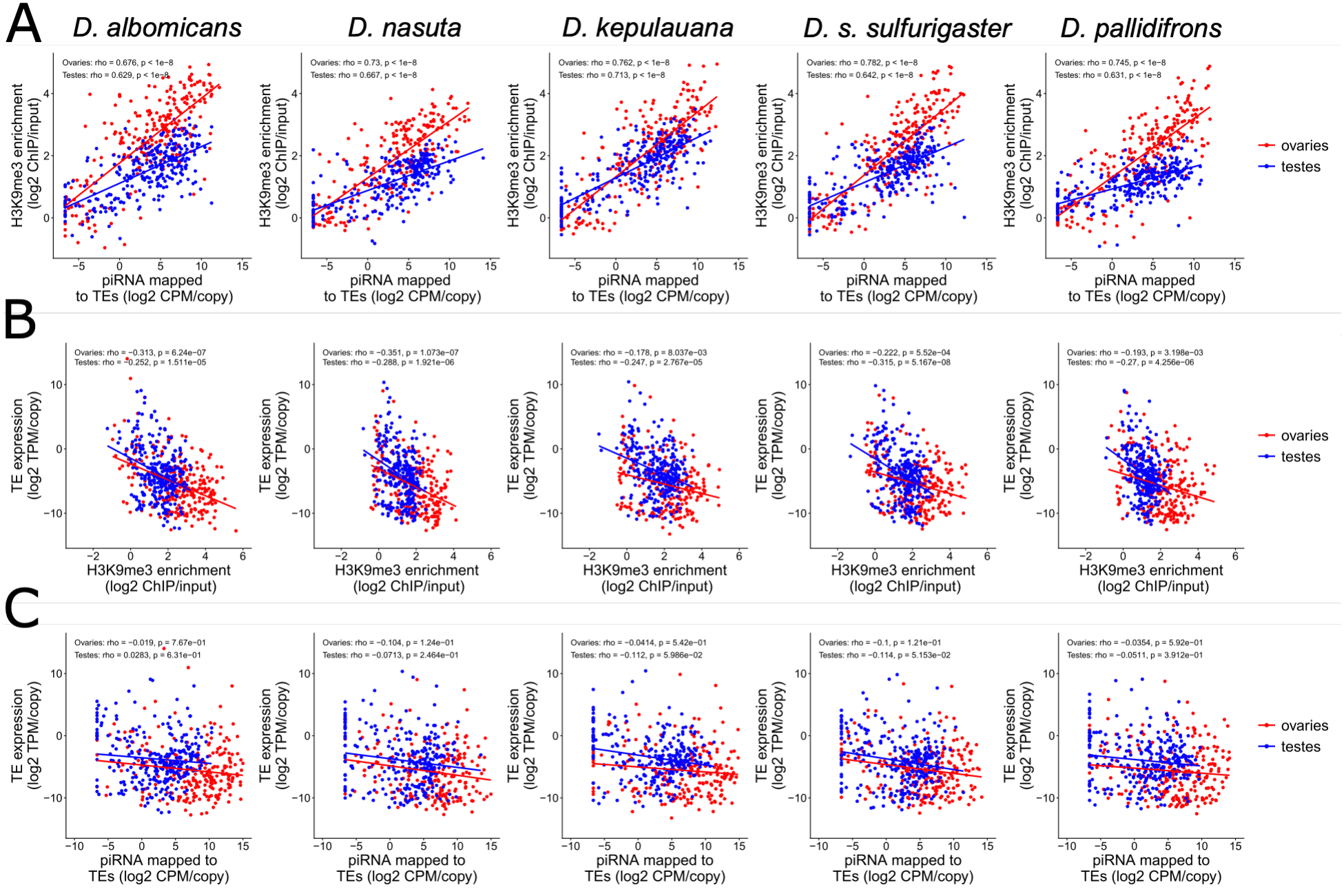
Relationships among H3K9me3 enrichment, piRNA abundance, and TE expression among transcriptionally active TEs. (A) Scatterplots showing the relationship between piRNA abundance (CPM/copy) and H3K9me3 enrichment in ovaries and testes across the five species. (B) Scatterplots showing the relationship between TE expression (TPM/copy) and H3K9me3 enrichment. (C) Scatterplots showing the relationship between TE expression (TPM/copy) and piRNA abundance (CPM/copy). Only TE families with detectable expression were included. Lines indicate fitted relationships for ovaries and testes, and the corresponding Spearman correlation coefficients and *p*-values are shown in each panel.

Heterochromatin formation should in turn induce transcriptional silencing and lower TE expression. Consistent with this expectation, we find a negative correlation between H3K9me3 enrichment and TE expression in both ovaries and testes, in all five species (ρ between -0.18 and -0.35 for ovaries and −0.25 and -0.32 for testes; **Figure 5B**), and this relationship is of comparable magnitude between sexes.

TE expression shows little correlation with piRNA mapping, in both ovaries (ρ between -0.10 and -0.02) and testes (ρ between -0.11 and 0.03; **Figure 5C**), and this relationship is not significant in any species, in either tissue. The expected direction of this correlation is not straightforward. On one hand, piRNAs silence TEs both by promoting heterochromatin formation and by guiding degradation of TE transcripts, so effective silencing could produce a *negative* correlation between piRNA abundance and TE expression. On the other hand, PIWI proteins use TE mRNA as substrate to generate new piRNAs and highly active TEs may launch a more robust piRNA response, which could instead produce a *positive* correlation reflecting more recent TE activity. The weak correlations we observe are compatible with both processes operating simultaneously, although their relative contributions cannot be inferred from these data.

We used partial regression to examine how H3K9me3 enrichment and piRNA abundance each relate to TE expression across families (see Methods, **Figures S13, S14**). These models indicate that the negative association between H3K9me3 enrichment and TE expression is robust and of comparable magnitude in both sexes once piRNA abundance is accounted for (**Figure S13**). After adjusting for H3K9me3, TE expression was positively associated with total TE-mapping piRNA abundance in both tissues of all five species, reaching significance in every comparison except *D. s. sulfurigaster* testes (*P* = 0.051; Figure S13). In strand-specific models, sense piRNA abundance was positively associated with TE expression in nine of ten comparisons at *P* < 0.05, whereas antisense piRNA abundance showed no significant association in either tissue (**Figure S14**). This pattern is consistent with more transcriptionally active TEs eliciting a stronger piRNA response by supplying more transcripts for sense piRNA production.

## Discussion

Transposable elements pose a challenge to their hosts, especially in the germline where new insertions can be transmitted to subsequent generations. We find a strikingly consistent sex difference in TE regulation across five species of the *Drosophila nasuta* group: testes show higher TE expression, reduced H3K9me3 enrichment at repetitive sequences, fewer TE-derived piRNAs, and a less comprehensive ping-pong response. Together, these results suggest that reduced TE suppression is a conserved property of the male gonad and involves both transcriptional and post-transcriptional genome defense. Previous work in *D. melanogaster* has shown that male and female germlines differ in their piRNA-producing loci and the repetitive elements they target (Chen, Kotov, et al. 2021). Our results extend these observations by showing that this sexual dimorphism is accompanied by a conserved reduction in both heterochromatic and piRNA-mediated TE defense in testes across multiple *Drosophila* species.

### The male gonad has a distinct heterochromatic environment

Testes show reduced amounts of H3K9me3 associated with repetitive sequences relative to ovaries, and this reduction is much weaker in male somatic tissue (Figure S6). H3K9me3 enrichment is negatively associated with TE expression to a similar extent in both sexes. This suggests that differences in TE suppression between male and female gonads result from differences in the extent of heterochromatin deposition, rather than in the ability of H3K9me3 to repress transcription once established. Why testes deposit less heterochromatin is unclear, but it may be connected to the unusual chromatin requirements of spermatogenesis (see below).

### The testis piRNA pathway is reduced but not globally defective

The piRNA pathway also differs substantially between male and female gonads. Testes devote a smaller fraction of their small-RNA pool to piRNAs and TE-derived piRNAs, and most piRNA pathway genes are more highly expressed in ovaries. Similar differences in piRNA source loci and targets have been described between male and female gonads in *D. melanogaster* (Quénerch’du et al. 2016; Chen, Kotov, et al. 2021). Fewer TE families show detectable ping-pong amplification in testes, yet individual TEs can generate strong ping-pong signals, suggesting that the piRNA pathway in testes is not simply impaired.

### Heterochromatin and piRNA abundance capture different aspects of TE defense

Across TE families, piRNA abundance is strongly positively correlated with H3K9me3 enrichment in both ovaries and testes, consistent with the established role of nuclear Piwi in directing heterochromatin formation and transcriptional silencing (Sienski et al. 2012; Le Thomas et al. 2013). H3K9me3 enrichment is negatively associated with TE expression in both tissues, including after adjustment for piRNA abundance. Although total piRNA abundance shows little bivariate correlation with TE expression, a positive association emerges after adjustment for H3K9me3 enrichment (Figure S13). In strand-specific models, sense piRNA abundance is positively associated with TE expression but not antisense piRNA abundance (Figure S14). TE transcripts provide substrates for the generation of sense piRNAs during ping-pong amplification, so more transcriptionally active families may elicit a stronger piRNA response (Gunawardane et al. 2007; Li et al. 2009; Czech and Hannon 2016).

At the same time, piRNA-guided silencing reduces TE transcript abundance, but the absence of a significant association between antisense piRNA abundance and TE expression does not imply that antisense piRNAs are ineffective at repression: steady-state expression does not reveal how strongly a TE would be expressed without silencing. (Chen, Kotov, et al. 2021) addressed this using *rhi* mutants, in which piRNA production from dual-strand clusters is disrupted. They found that sex differences in TE derepression correlate with sex differences in antisense piRNA production, supporting preferential deployment of piRNA defenses against TEs with greater expression potential in the corresponding sex. Thus, H3K9me3 enrichment marks a repressive chromatin state, whereas piRNA abundance reflects a combination of targeting, precursor availability, and amplification, rather than providing a simple measure of the strength of TE suppression.

### Why is TE suppression stronger in ovaries than testes?

Why female gonads consistently maintain stronger TE defense remains unclear. One possibility is that selection for TE suppression is particularly strong in females because oocytes transmit not only chromosomes but also the cytoplasmic piRNA pool that helps establish TE repression in the next generation. Maternal piRNAs are critical for silencing inherited transposons and preventing hybrid dysgenesis in *Drosophila* (Brennecke et al. 2008), and ovaries contain a specialized somatic follicle-cell piRNA pathway that provides an additional layer of TE control (Malone et al. 2009).

Conversely, the male germline may face particular challenges to both transcriptional and post-transcriptional TE suppression. The male germline may face a trade-off between the chromatin remodeling required for spermatogenesis and transcriptional repression of TEs. In *D. melanogaster*, decondensation and transcription of normally heterochromatic Y-linked fertility genes coincide with a burst of TE expression in spermatocytes, suggesting that opening chromatin to support male germline gene expression can also expose repetitive sequences to transcription (Lawlor et al. 2021). More broadly, spermatogenesis requires extensive chromatin remodeling before the histone-to-protamine transition (Rathke et al. 2007; Awe and Renkawitz-Pohl 2010). Transcription of heterochromatic repetitive DNA may itself facilitate this remodeling: disrupting AAGAG satellite transcription causes retention of H3K9me3, defective protamine incorporation, and impaired sperm DNA compaction (Kumon et al. 2026). In our species, the excess of testis-biased expression extends beyond TEs, with substantially more genes and intergenic regions showing testis-biased than ovary-biased expression across all five species (**Figures S15, S16**), consistent with a broad difference in transcriptional activation of the genome between the gonads. Thus, the more permissive chromatin environment required for normal spermatogenesis may inherently compromise transcriptional repression of TEs.

At the same time, the testis piRNA pathway may face additional demands from sex chromosome conflict. In *D. melanogaster*, Y-linked *Su(Ste)* piRNAs suppress the X-linked meiotic driver *Stellate*, and *Su(Ste)* piRNAs can occupy nearly half of the total testis piRNA pool; expansion of *Stellate* appears to have selected for increased expression of the general piRNA effectors Aub and AGO3 (Chen et al. 2025). More broadly, newly evolved Drosophila sex chromosomes contain extensively co-amplified X- and Y-linked gene families that are targeted by testis small RNAs, consistent with RNAi-mediated suppression of sex chromosome drive (Bachtrog et al. 2019; Ellison and Bachtrog 2019). Consistent with substantial investment of the male piRNA pathway in meiotic conflicts, we find that a larger fraction of testis piRNAs target non-TE derived sequences, including protein-coding genes. Together, these observations suggest that male germ cells may face greater challenges at both levels of genome defense: transcriptional silencing is constrained by the need to open and remodel heterochromatin during spermatogenesis, while the post-transcriptional silencing machinery may be engaged in suppressing sex-chromosome conflicts, potentially limiting its capacity for broad TE control.

Future work using stage- or cell-type-specific profiling and direct measurements of new TE insertions will help determine when and where TE repression is relaxed in testes, and whether elevated TE transcription results in increased heritable transposition. Together, our results reveal a conserved sex-specific asymmetry in TE defense across the *D. nasuta* group. Ovaries deploy more extensive heterochromatic and piRNA-mediated repression, whereas testes appear to operate in a more permissive regulatory environment in which these defenses are reduced but remain functional.

## Materials & Methods

### Fly Strains and tissue dissections

Testes and ovaries were dissected from *D. albomicans* 15112-1751.03, *D. nasuta* 15112-1781.00, *D. kepulauana* 15112-1761.03, *D. s. sulfurigaster* 15112-1831.01, and *D. pallidifrons* PN175_E-19901 from 5-12-day-old adults. Dissections were performed under a light microscope in 1x PBS in sets of five pairs and flash frozen on dry ice. Flies were reared at 23 °C on molasses food, and mated adults were used. 3 biological replicates were collected per species and tissue for ChIP-seq and small RNA-seq.

### Testes/ovaries ChIP and library preparation

The H3K9me3 and H3 ULI-NChIP experiments were performed using a modified version of the protocol described by (Brind’Amour et al. 2015). For each immunoprecipitation, five pairs of ovaries or ten pairs of testes were used. Tissues were homogenized with an electric pestle tissue grinder in 1× PBS containing protease inhibitor (Roche, Cat. No. 4693132001). Samples were centrifuged at 500 × *g* at 4°C to pellet the cells, the supernatant was removed, and the pellet was resuspended in Nuclei EZ Lysis Buffer (Sigma-Aldrich, Cat. No. N3408).

Chromatin was fragmented by adding MNase to a final concentration of 2 U/µl and incubating the nuclei preparations for 7.5 min at 37°C. Digestion was terminated by adding 11 µl of 0.1 M EDTA. Adult *D. melanogaster* Canton-S males were processed in parallel using the same procedure, and 2 µl of the resulting preparation was added to each sample as a spike-in control. Digested nuclei were diluted to a final volume of 400 µl with ChIP buffer (20 mM Tris-HCl, pH 8.0; 2 mM EDTA; 150 mM NaCl; 0.1% Triton X-100; 1× protease inhibitor cocktail) and divided into 40-µl and 360-µl aliquots for input and ChIP, respectively.

Before immunoprecipitation, antibodies against H3K9me3 (Diagenode, Cat. No. C15410056) or H3 (Abcam, Cat. No. ab1791) were incubated with Dynabeads (Thermo Fisher Scientific, Cat. No. 10002D) for 3 h to generate antibody-bead complexes. The antibody-bead complexes were then incubated overnight with the chromatin preparations. DNA from ChIP and input samples was extracted by phenol-chloroform purification using MaXtract High Density tubes (Qiagen, Cat. No. 129046), followed by ethanol precipitation and resuspension in 30 µl of nuclease-free water. DNA was further purified to remove residual salts using AMPure XP beads at a 2:1 bead-to-sample ratio (60 µl beads per 30 µl sample) and eluted in 10 µl of nuclease-free water.

Sequencing libraries were prepared using the SMARTer ThruPLEX DNA-Seq Kit (Takara, Cat. No. R400674). Library concentrations were measured using the Qubit dsDNA High Sensitivity Assay Kit (Thermo Fisher Scientific, Cat. No. Q32854). Library quality was assessed using the Bioanalyzer High Sensitivity DNA Analysis Kit (Agilent, Cat. No. 5067-4626) and by qPCR at the Functional Genomics Laboratory at UC Berkeley. All libraries were sequenced as 150-bp paired-end reads on a NovaSeq X at the Vincent J. Coates Genomics Sequencing Laboratory at UC Berkeley.

### Small RNA isolation, library preparation, and sequencing

Small RNAs were isolated using the TraPR Small RNA Isolation Kit (Lexogen, Cat. No. 128.24). For each isolation, 15 pairs of ovaries or 30 pairs of testes were used. The quality and concentration of the isolated small RNAs were assessed using the Bioanalyzer Small RNA Kit (Agilent, Cat. No. 5067-1548). Small RNA libraries were prepared using the Small RNA-Seq Library Prep Kit (Lexogen, Cat. No. 052.24). For libraries containing excess adapter products, an additional size-selection step using the Pippin Prep system was performed by the Functional Genomics Laboratory at UC Berkeley.

Library concentrations were measured using the Qubit dsDNA High Sensitivity Assay Kit (Thermo Fisher Scientific, Cat. No. Q32854). Library quality was assessed using the Bioanalyzer High Sensitivity DNA Analysis Kit (Agilent, Cat. No. 5067-4626) and by qPCR at the Functional Genomics Laboratory at UC Berkeley. All small RNA libraries were sequenced on a NovaSeq X at the Vincent J. Coates Genomics Sequencing Laboratory at UC Berkeley, using either 100-bp single-end or 50-bp paired-end sequencing.

### TE/Repeat annotations

For repeat annotation, we used the TE consensus library from (Wei et al. 2022) and annotated each genome with RepeatMasker (Smit et al. 2013) using the command *RepeatMasker -s -lib <TELibrary>*.

### RNA-seq processing, mapping, and counts

For gene and repeat expression analyses, we used RNA-seq data generated by (Wei et al. 2022). Reads were first trimmed with Trim Galore (Krueger 2026) using *trim_galore --illumina -paired*. Trimmed reads were then mapped to the corresponding species genome with STAR (Dobin et al. 2013) using the following parameters: *--genomeDir $star_index --readFilesIn $read1 $read2 --readFilesCommand pigz -dc --runThreadN 6 --outSAMtype BAM SortedByCoordinate --outFileNamePrefix ${out_prefix} --outFilterMultimapNmax 1000 --winAnchorMultimapNmax 1000 --alignIntronMax 1 --outSAMmultNmax* -1 --outSAMprimaryFlag AllBestScore --outSAMattributes NH HI AS nM XS.

Gene counts were obtained with featureCounts (Liao et al. 2014) using each genome’s gene annotation and the options featureCounts -p -countReadPairs -s 2. TE and repeat counts were obtained with featureCounts using -p --countReadPairs -M -O --fraction, allowing multimapping reads to contribute fractionally according to the number of genomic locations to which they mapped.

### RNA-seq differential expression analysis

For differential expression analysis of sex-biased TEs, gene and TE/repeat counts were combined into a single count matrix for each species, with fractional TE/repeat counts rounded to the nearest integer.

Differential expression was then assessed using DESeq2 (Love et al. 2014). TEs with an adjusted *p*-value < 0.05 and log2 fold change > 1 were classified as testis-biased, whereas TEs with an adjusted *p*-value < 0.05 and log2 fold change < −1 were classified as ovary-biased.

Differential expression of piRNA pathway genes between testes and ovaries (Figure 3B) was assessed with the same DESeq2 models. For each species, we used the nucleotide sequence of an annotated copy of each piRNA pathway gene as a BLASTN query to identify homologous copies in the corresponding genome assembly (**Table 3**).

### RNA-seq TPM calculation

Gene expression was quantified as transcripts per million (TPM) using the following formula:

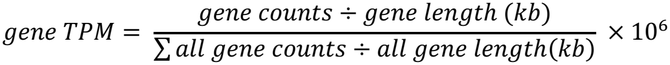

For TEs, TPM was calculated using a modified normalization in which TE read counts were normalized to the total expression of protein-coding genes. To account for differences in TE copy number, TE expression was further normalized by genomic DNA coverage, yielding a copy-number-normalized expression measure (TPM/copy).

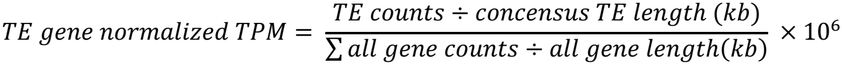

### DNA-seq and candidate Y-enriched TEs

To identify Y-enriched TEs, we mapped male and female genomic DNA sequencing reads from (Wei et al. 2022) to the consensus TE library using *bwa mem* (Li and Durbin 2009) with default parameters. Read depth for each TE was calculated using *bedtools coverage* (Quinlan and Hall 2010). For each species and sex, TE coverage was normalized by the median genomic read depth calculated across 20-kb autosomal windows. We then calculated the ratio of normalized male to female coverage for each TE. TEs with a log2 male-to-female coverage ratio > 1 were classified as Y-enriched.

### ChIP sequencing and data processing

ChIP-seq reads were first trimmed using Trim Galore (Krueger 2026) with *trim_galore --illumina -paired*. Following the approach of (Wei et al. 2021), trimmed reads were mapped to a combined reference genome consisting of the focal species genome and the *D. melanogaster* genome using *bwa mem* with default parameters, with mapping parallelized using GNU Parallel (Tange 2011).

Mapped reads were parsed with a custom Perl script to assign each read to its corresponding species genome, and reads with ambiguous assignments were discarded. Reads were then sorted using SAMtools (H. Li et al. 2009), and read counts per genomic site or window were calculated using bedtools coverage (Quinlan and Hall 2010) with the *-counts -sorted* options. Reads mapping to TEs were quantified using featureCounts (Liao et al. 2014) with the options *-p --countReadPairs -M -O --fraction -F*, using the RepeatMasker annotation for the corresponding species genome.

### ChIP enrichment calculation

For ChIP enrichment calculations, we first calculated the mean coverage of the ChIP and corresponding input samples in 20-kb genomic windows. For each sample, the median coverage across all autosomal windows was then used as a normalization factor. ChIP and input coverage values were divided by their respective median autosomal coverage to account for differences in sequencing depth. ChIP enrichment was then calculated as:

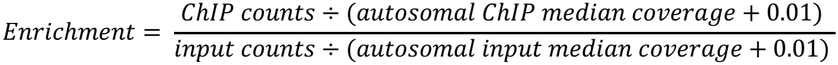

### Small RNA-seq data processing, mapping, counts

Reads were first trimmed using Trim Galore (Krueger 2026). We then followed a workflow similar to (Chen, Kotov, et al. 2021) to filter and map the small RNA reads. Briefly, trimmed reads were first mapped to a reference library of *D. virilis* miRNAs, tRNAs, rRNAs, snRNAs, and snoRNAs obtained from miRBase and Rfam using Bowtie (Langmead et al. 2009) with the parameters *-v 3 -k 1*. Reads that did not map to these RNA classes were subsequently mapped to the corresponding species genome. Reads 23-30 nt in length were classified as piRNAs. Read counts mapping to annotated TEs and genes were quantified using featureCounts (Liao et al. 2014) with the species-specific repeat and gene annotations, respectively.

### Small RNA-seq CPM calculation

Because the composition of small RNAs differs substantially between testes and ovaries, we identified a stable set of conserved miRNAs to use for normalization of piRNA abundance. We first removed known testis-biased miRNAs from the miRNA set. Counts for the remaining miRNAs were converted to counts per million (CPM) using the formula below:

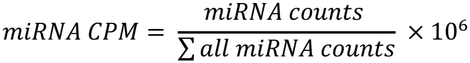

CPM values were log2-transformed, and miRNAs showing a greater than twofold difference between testes and ovaries in at least one species were excluded. We then calculated the variance of the remaining miRNAs across samples and removed miRNAs with variance > 4. The resulting set of stable miRNAs was used as an internal normalization reference, with the summed counts of these miRNAs serving as the denominator for normalization of piRNA counts according to the formula below:

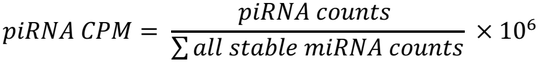

For TE-associated piRNA abundance, copy-number-normalized piRNA values (piRNA CPM/copy) were calculated by dividing the normalized piRNA CPM for each TE family by its genomic DNA coverage.

### Ping-pong z-score calculation

We first converted mapped piRNA reads to BED format and assigned reads to annotated TEs using bedtools intersect (Quinlan and Hall 2010) with the species-specific TE annotation. Using a custom R script, reads were classified as sense or antisense relative to the orientation of the annotated TE.

For each TE family, we constructed strand-specific 5′-to-5′ overlap histograms between oppositely oriented piRNA reads for offsets of 1-30 nt, with the characteristic ping-pong signal expected at a 10-nt overlap. A ping-pong z-score was calculated for each TE family using the formula below:

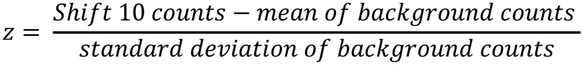

Weighted ping-pong z-scores were calculated by multiplying the z-score for each TE family by its normalized piRNA CPM.

### Statistical correlations and regression modeling

For correlation and regression analyses, TE expression (TPM) and piRNA abundance (CPM) were further normalized by TE copy number, estimated as TE genomic read depth divided by median genomic coverage, yielding TPM/copy and CPM/copy, respectively. This normalization makes these measures comparable to H3K9me3 enrichment, which is calculated relative to Input and therefore inherently accounts for differences in TE copy number. Sense and antisense piRNA counts were defined according to the orientation of mapped reads relative to the annotated TE orientation. Pairwise associations were evaluated using Spearman’s rank correlation, and we report Spearman’s ρ and the associated *p*-value.

To disentangle the relationships among TE expression, piRNA abundance, and H3K9me3 enrichment, we fitted linear regression models separately for each species (*D. albomicans, D. nasuta, D. kepulauana, D. s. sulfurigaster*, and *D. pallidifrons*) and tissue (ovaries and testes). Our primary analyses excluded TE families with no detectable expression. Parallel bivariate and regression analyses including all 318 TE families are presented in **Figures S13, S16, S17 and Tables S3-S5**.

With TE expression as the response variable, we evaluated three model structures:

Unstranded model

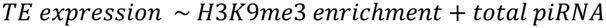

Stranded additive model

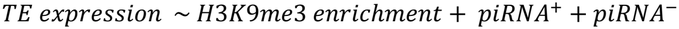

Stranded interaction model

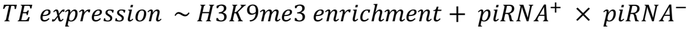

We also fitted reciprocal models using H3K9me3 enrichment as the response variable:

Unstranded model

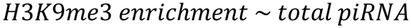

Stranded additive model

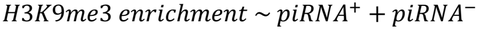

Stranded interaction model

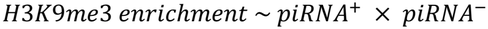

Nested models were compared using sequential analysis of variance (ANOVA) with F-tests. We report the change in degrees of freedom (ΔDF), F statistic, nominal *p*-value, and Benjamini-Hochberg-adjusted *p*-value for each comparison. Partial *R*^2^ values were calculated to quantify the proportion of variance uniquely explained by each predictor.

## Data availability

Sequencing data generated in this study have been deposited in NCBI under accession SUB16398688. RNA-seq and genomic data were previously published (Wei et al. 2022).

## Code availability

Scripts used for the analyses are available at https://github.com/caroluscha/nasuta-group-TE.

## Acknowledgements

This work was supported by NIH grant R01GM101255 to DB.

## Author contributions

C.C. and D.B. designed the study; C.C. performed experiments and analyses; D.B. wrote the manuscript with the input of all authors. During the preparation of this manuscript, the authors used ChatGPT to improve readability and clarity. After using this tool, the authors reviewed and edited the content as needed and take full responsibility for the content of the publication.

