## Supplementary Material for "Reduced transposable element defense in the male germline across the *Drosophila nasuta* group"

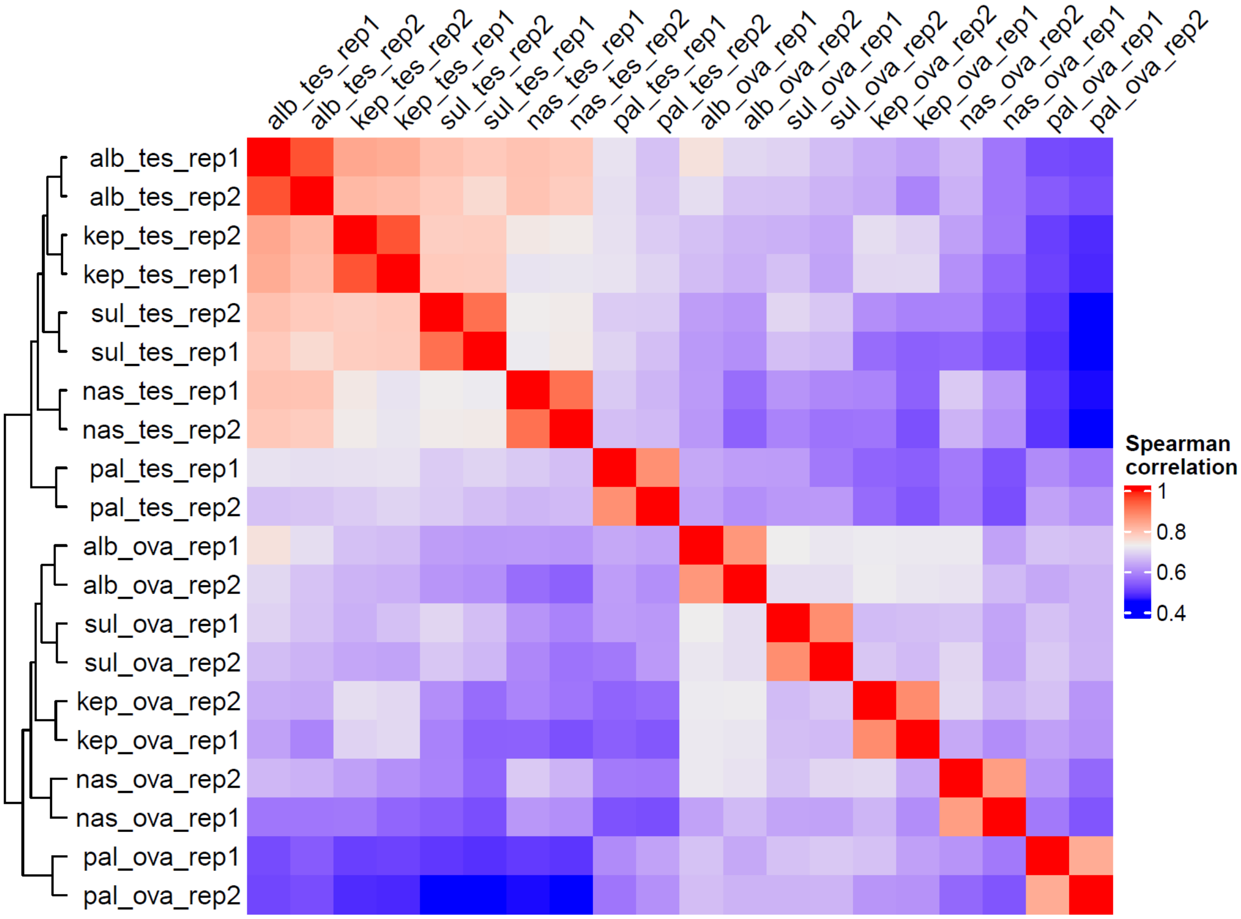


**Figure S1. Correlation of RNA-seq replicates.** Correlation heatmap of TE expression TPM of all replicates (318 TEs).

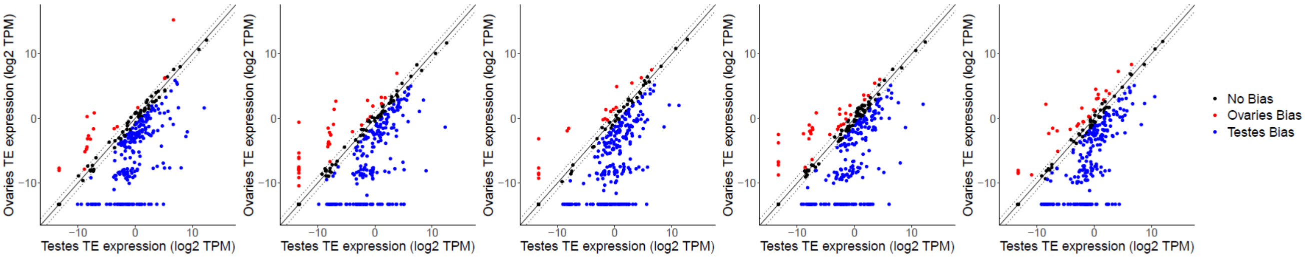


**Figure S2. Dot plot of TE expression in testis vs. ovaries**

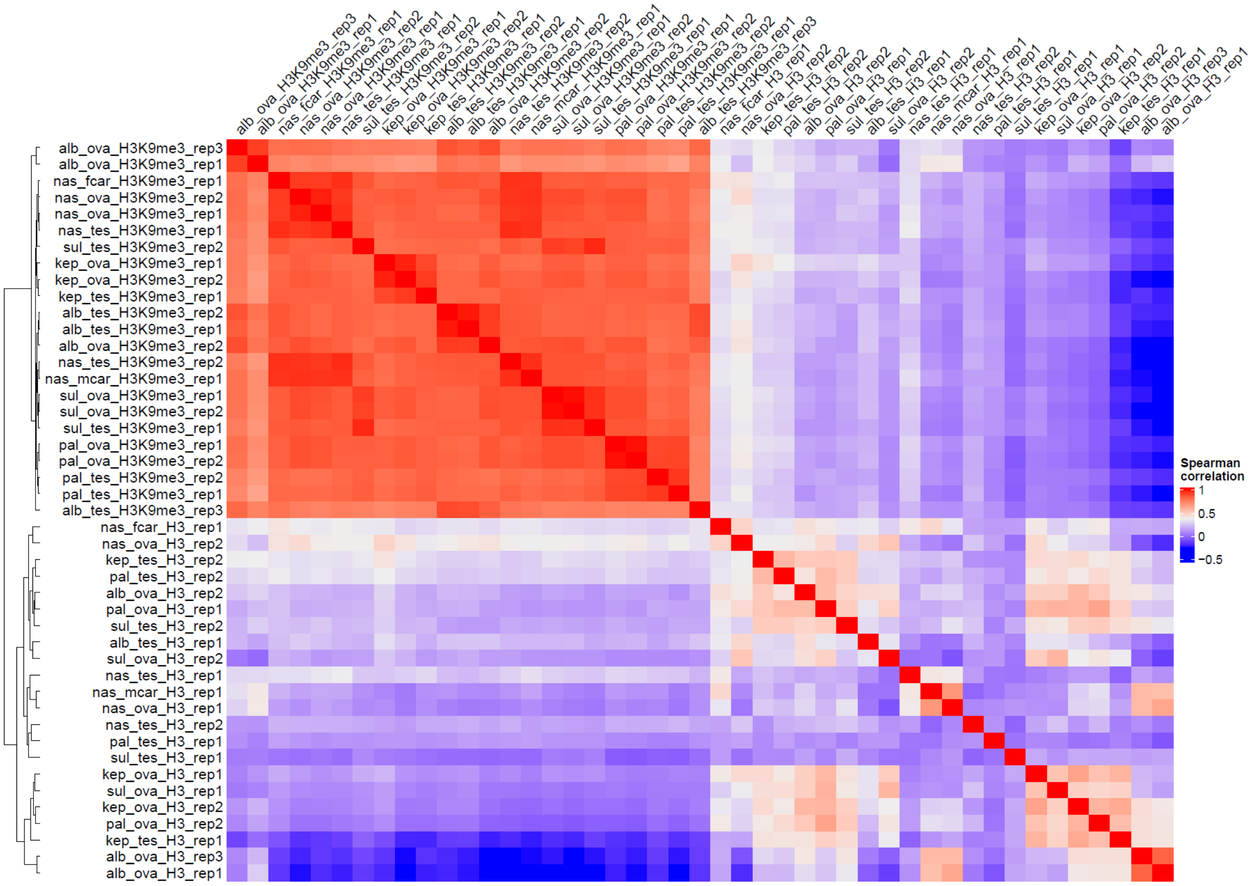



**Figure S3. Correlation of ChIP-seq replicates** Correlation heatmap of TE H3K9me3 of all replicates (318 TEs).

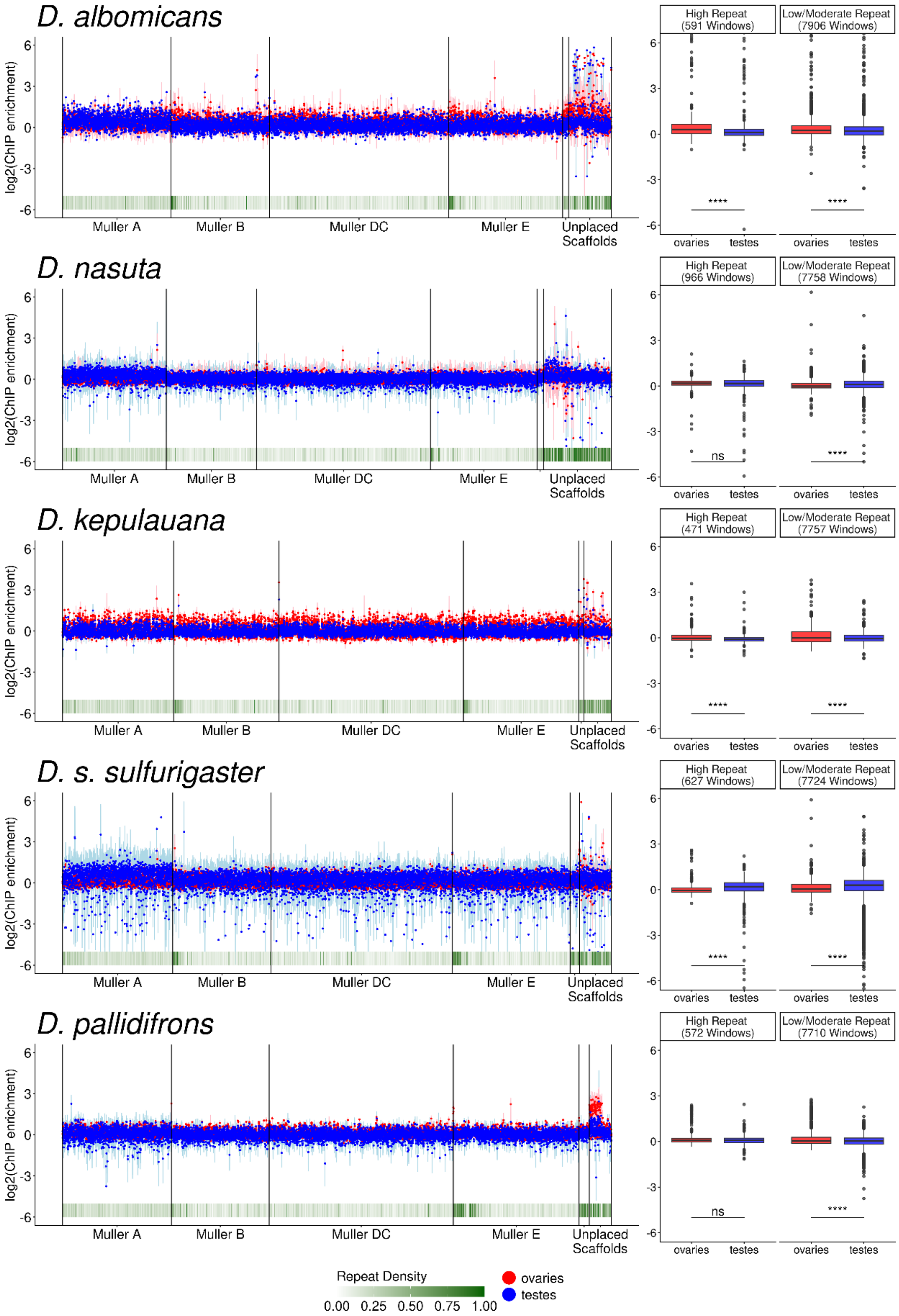


**Figure S4. H3 ChIP genome wide plots**

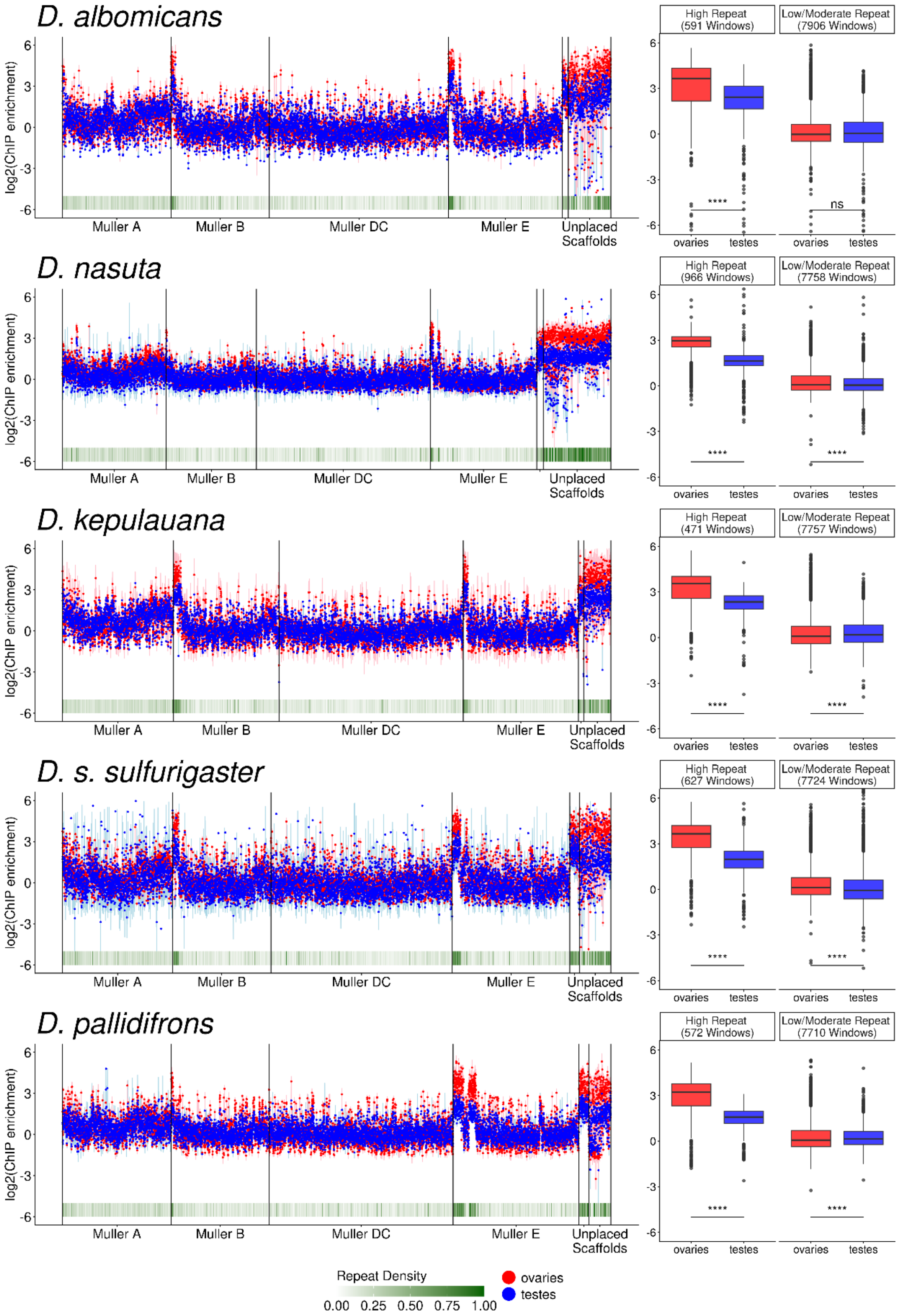


**Figure S5. H3K9me3 enrichment normalized by H3 ChIP counts.** Genome-wide dot plots of H3K9me3 enrichment normalized by H3 counts instead of input.

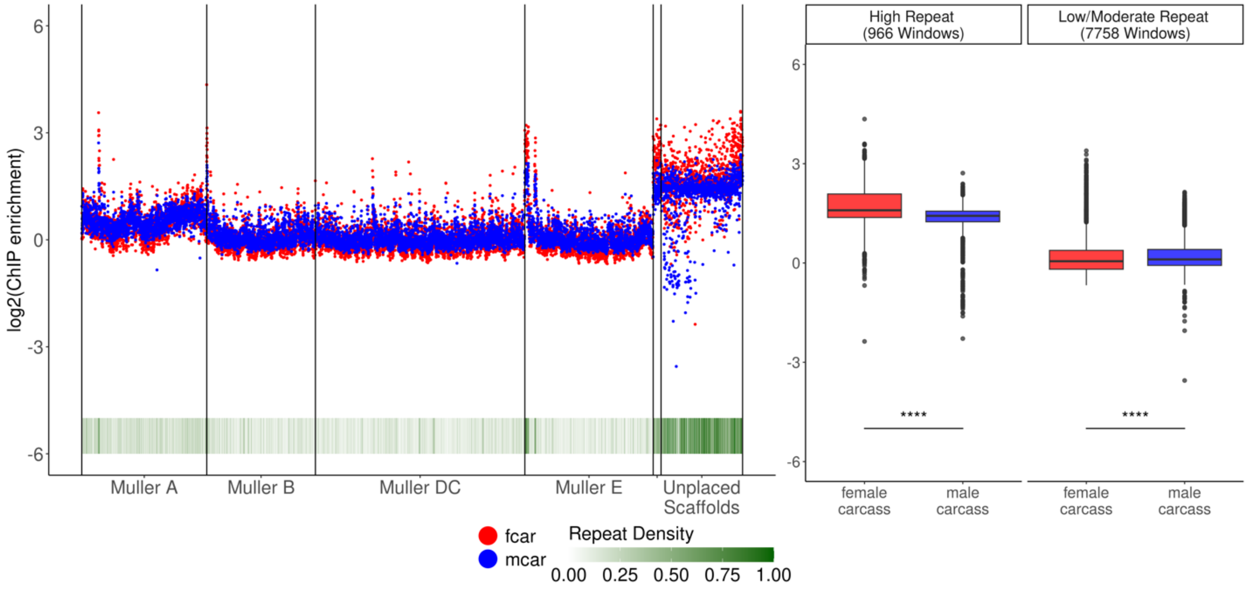



**Figure S6. H3K9me3 enrichment (normalized by Input) for male and female carcass in D. *nasuta*.**

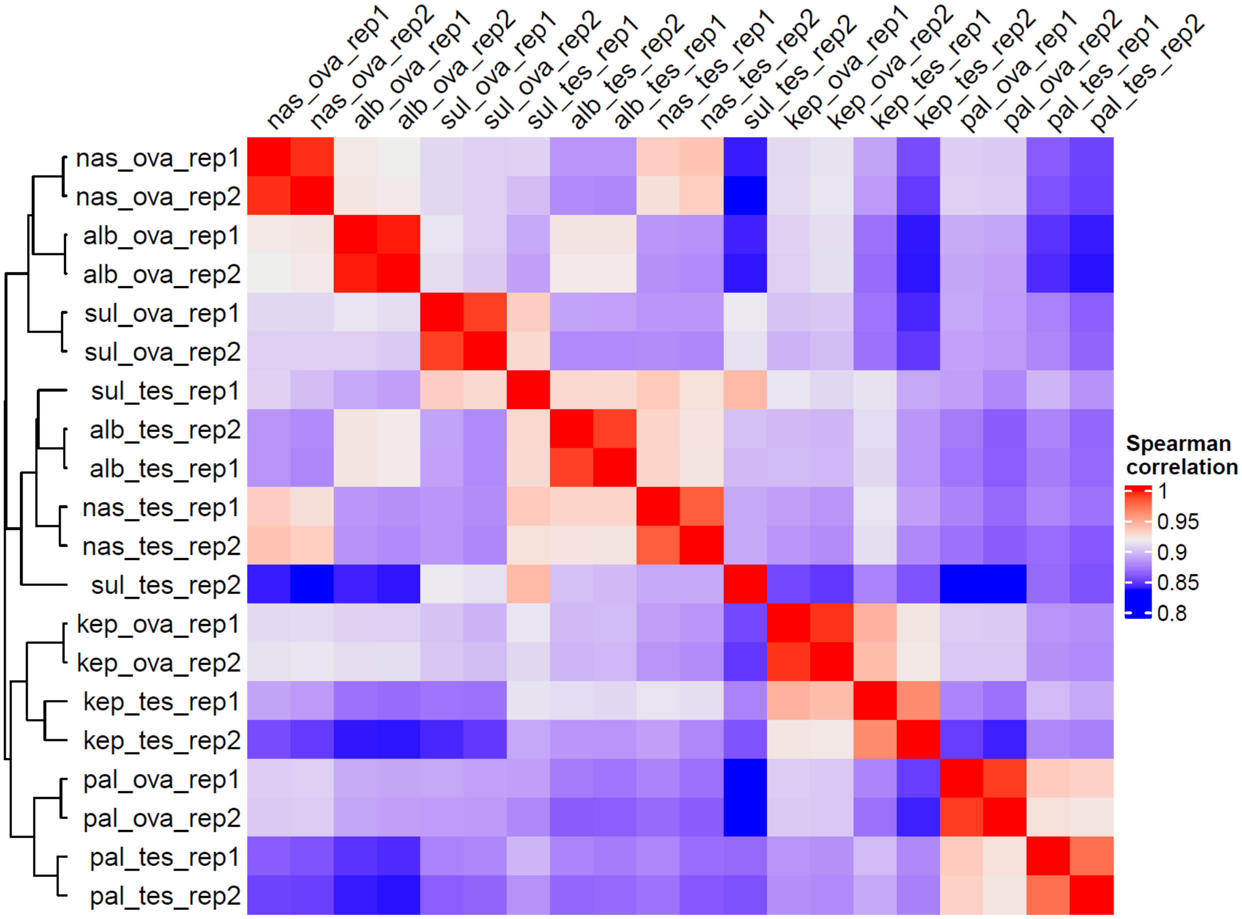


**Figure S7. Correlation of small RNA-seq replicates** Correlation heatmap of TE piRNA CPM of all replicates (318 TEs).

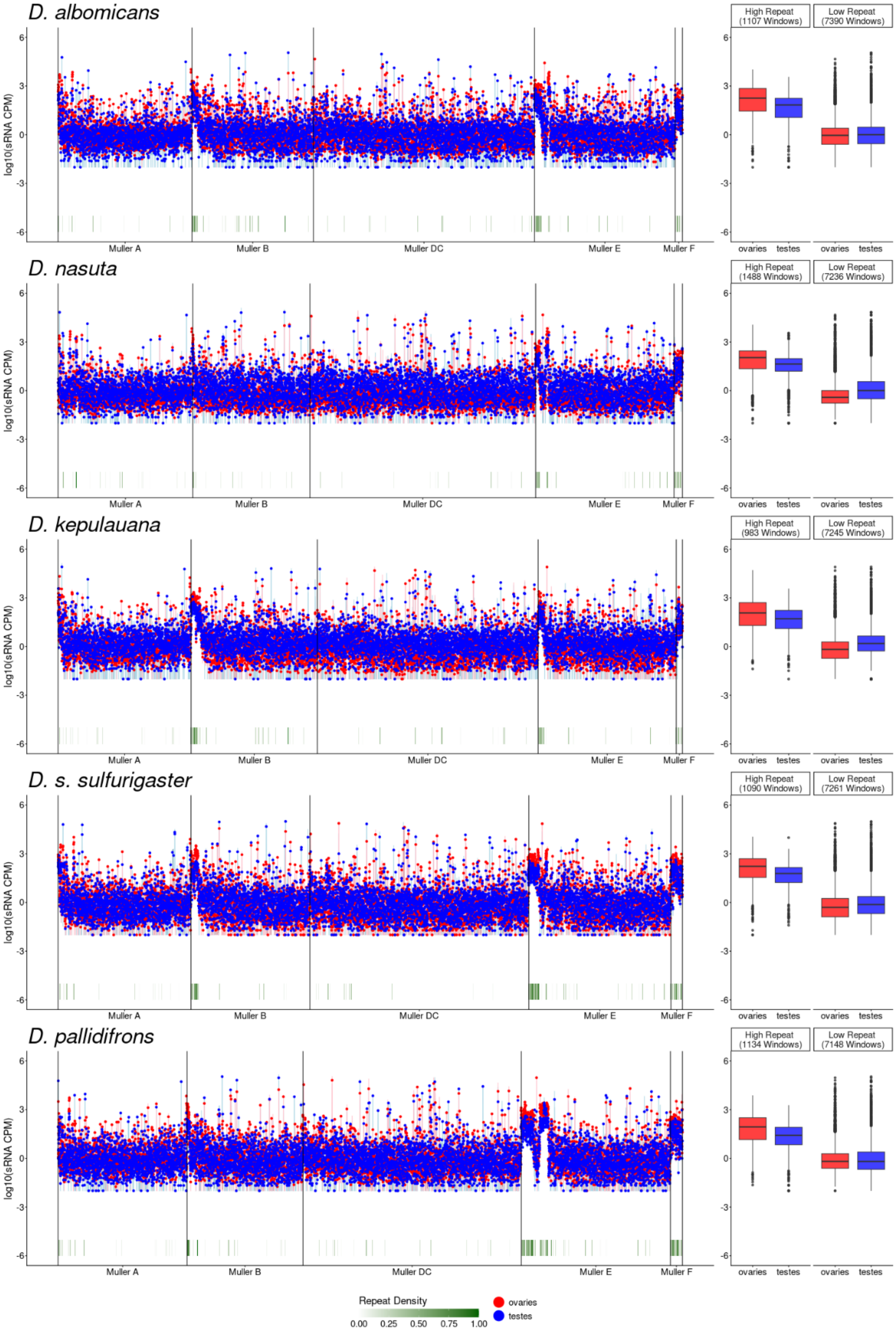


**Figure S8. piRNA CPM genome wide**

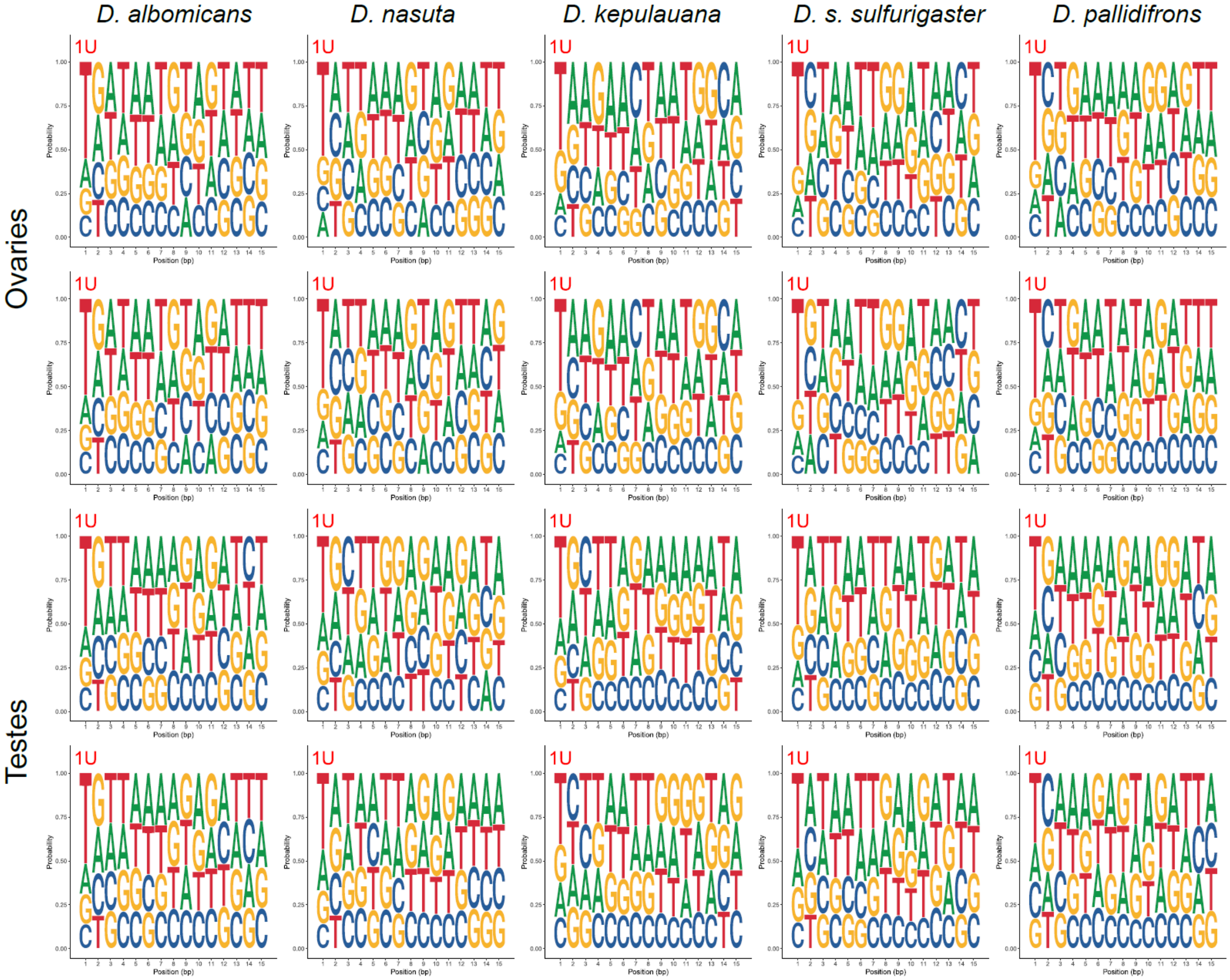


**Figure S9. piRNA reads sequence logos**

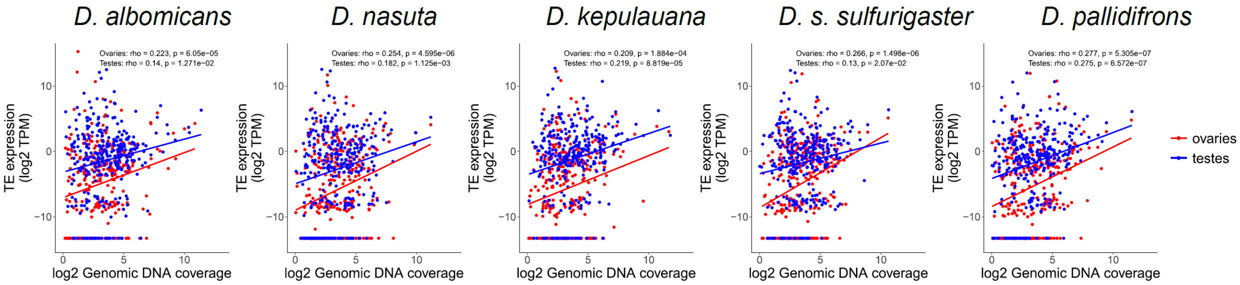


**Figure S10. Dot plot of total TE expression (TPM) vs TE copy number (normalized genomic coverage)**

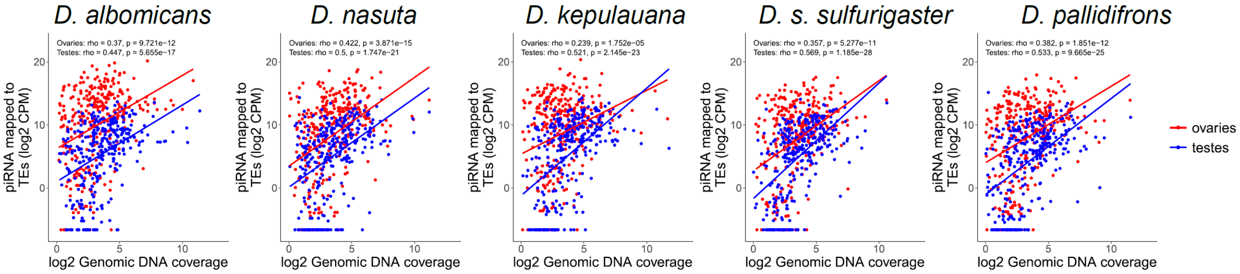


**Figure S11. Dot plot of total piRNA mapping to TEs (CPM) vs TE copy number (normalized genomic coverage)**

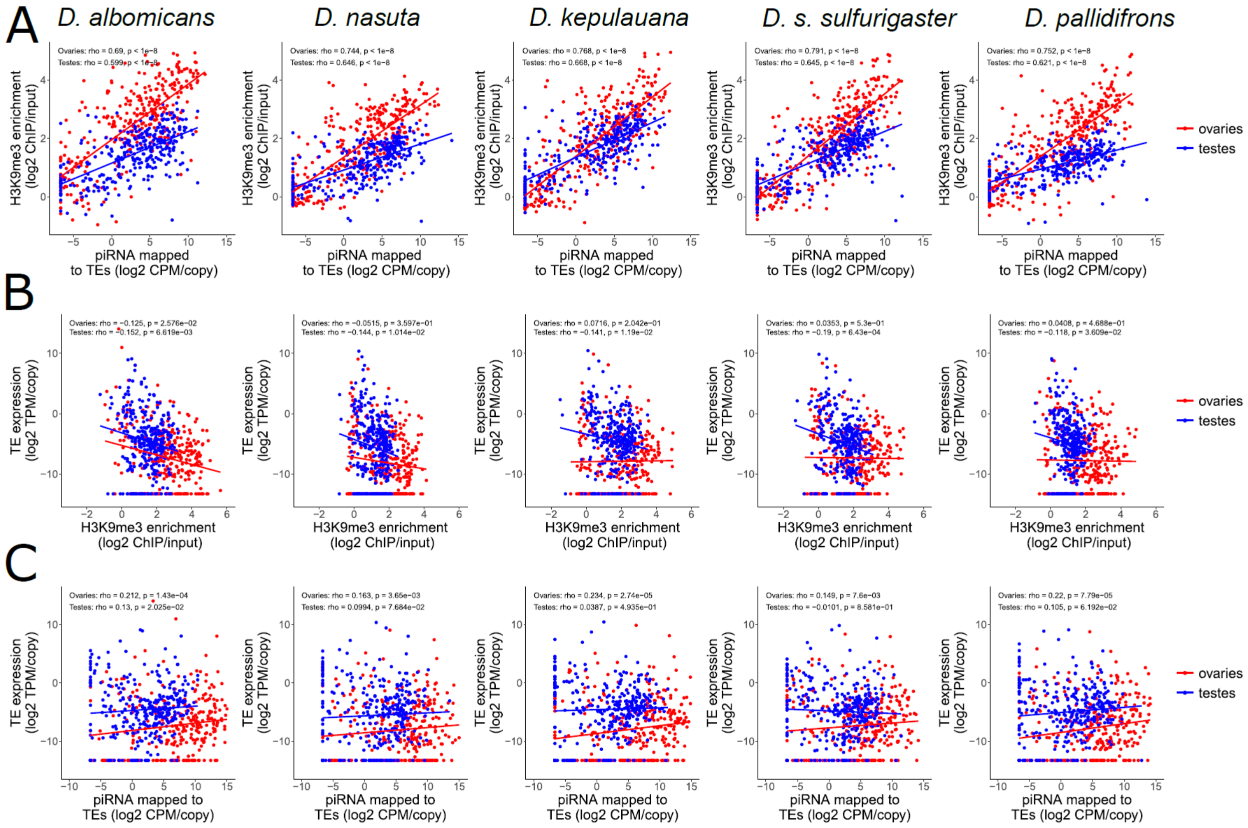


**Figure S12. Dot plot of bivariate correlations between total piRNA mapping to TEs (CPM), TE expression (TPM), and H3K9me3 enrichment that includes all 318 TEs.** (A) Dot plot correlating piRNA CPM/copy and H3K9me3 enrichment with a linear fit for testes and ovaries across all species. (B) Dot plot correlating TE expression TPM/copy and H3K9me3 enrichment with a linear fit for testes and ovaries across all species. (C) Dot plot correlating TE expression TPM/copy and piRNA CPM/copy with a linear fit for testes and ovaries across all species.

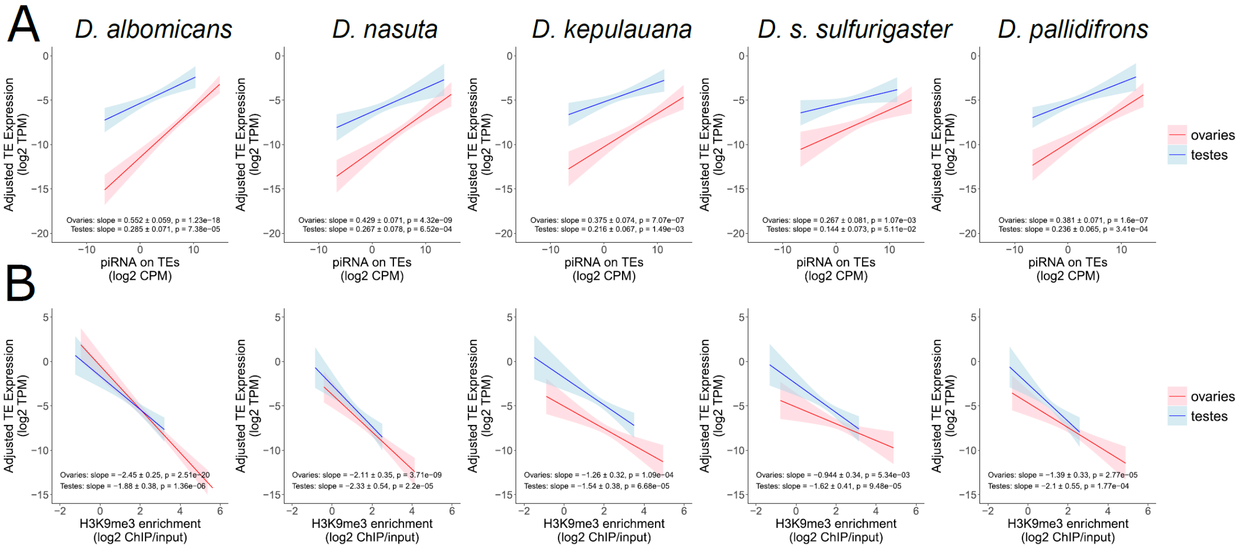


**Figure S13. Linear model of TE expression, piRNA, and H3K9me3 that includes all 318 TEs.** (A) Partial effect plot of piRNA CPM/copy vs adjusted TE expression TPM/copy when holding H3K9me3 enrichment constant. (B) Partial effect plot of H3K9me3 enrichment vs adjusted TE expression TPM/copy when holding piRNA CPM/copy constant.

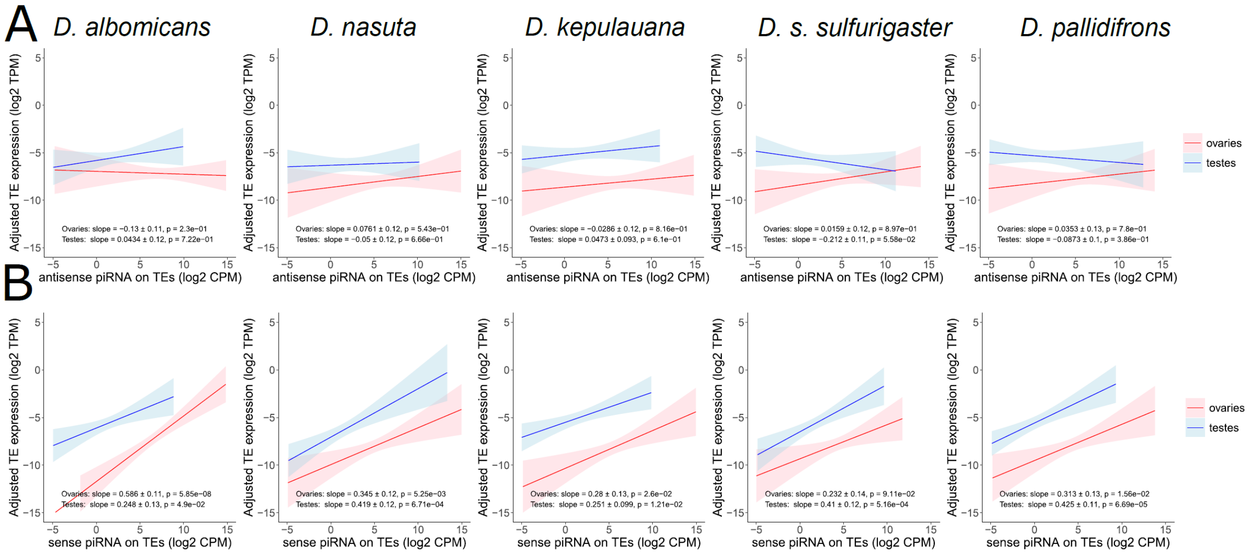


**Figure S14. Linear model of TE expression vs piRNA sense and antisense strands that includes all 318 TEs.** (A) Partial effect plots of antisense piRNA CPM/copy vs adjusted TE expression when holding sense piRNA CPM/copy and H3K9me3 enrichment constant. (A) Partial effect plots of sense piRNA CPM/copy vs adjusted TE expression when holding antisense piRNA CPM/copy and H3K9me3 enrichment constant.

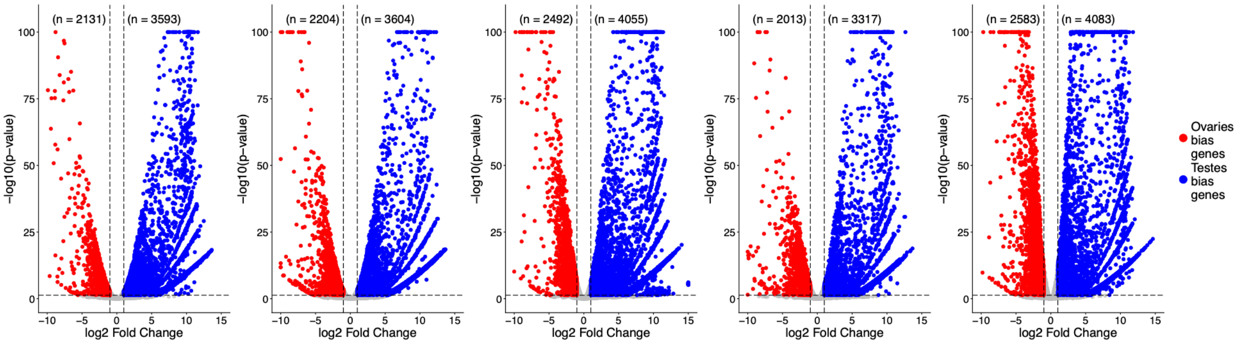



**Figure S15. Differential expression of all genes**

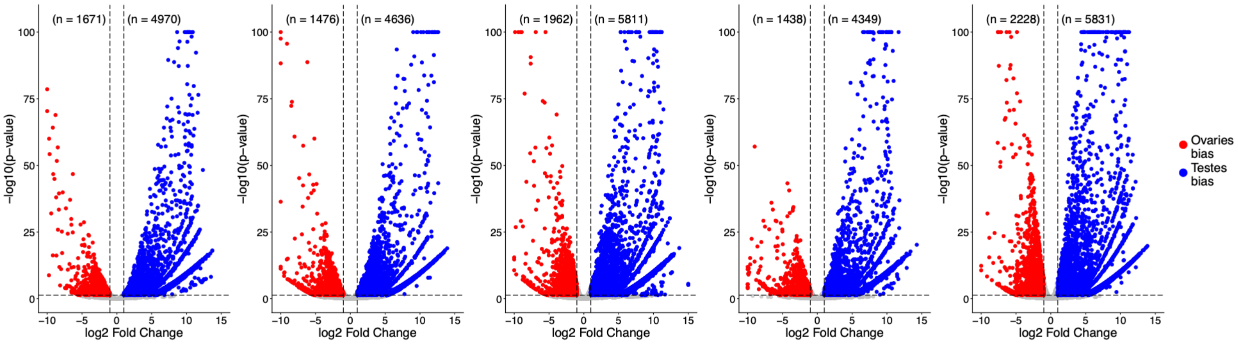


**Figure S16. Differential expression of intergenic regions**
